# An ancestral intron set records the origin of SWEET transporters

**DOI:** 10.64898/2026.12.02.770822

**Authors:** Md Jonaid Hossain, Rozenn Le Hir

**Affiliations:** Université Paris-Saclay, INRAE, AgroParisTech, Institute Jean-Pierre Bourgin for Plant Sciences, 78000, Versailles, France

**Keywords:** SWEET transporters, intron phase, intron gain and loss, protodomain, gene fusion and duplication, last eukaryotic common ancestor

## Abstract

Gene fusion and internal duplication build proteins from repeated modules, but selection reshapes the modules until protein sequence barely records how they were joined. Eukaryotic SWEET sugar transporters, built from two triple-helix bundles (THBs), are thought to have arisen near the last eukaryotic common ancestor by fusion of two prokaryotic single-THB SemiSWEETs. Intron positions offer an independent record: an intron interrupts the reading frame at one of three points, its phase, and both position and phase are inherited. Here we show that the two halves of SWEET genes carry opposite intron-phase registers. Across 146 land-plant genomes, phase 0 accounts for 1.5% of introns in the first THB and 99.2% in the second, and a phase-0 intron marks the junction. The register rests on five ancestral intron positions: only 9 of 13,343 introns there break the register, against 80 of 173 at positions present in eight genomes or fewer, as expected of inheritance rather than present-day constraint. Three of the five recur at the same phases in opisthokonts, and two also in amoebozoans, alveolates, oomycetes and metamonads, whereas prokaryotic homologues have one THB. A model of intron gain and loss places both, and hence the two-THB gene, in the last eukaryotic common ancestor. Recombination, unequal constraint and coding-sequence composition do not explain the register, which is compatible with both fusion and the duplication of an intronless gene. Intron positions and phases thus record, independently of protein sequence, how early the two halves of an ancient protein were joined.

## Introduction

SWEET proteins are bidirectional, energy-independent sugar uniporters present in bacteria, archaea and eukaryotes. In plants they participate in phloem loading (Chen et al. 2012), pollen nutrition, nectar secretion and seed filling (Eom et al. 2015), and the partitioning of sugars between cytosol and vacuole (Keller et al. 2026), and several are susceptibility factors for bacterial pathogens (Chen et al. 2010). The family is defined by the MtN3/slv domain (Pfam PF03083), which folds into a triple-helix bundle (THB).

Prokaryotic SemiSWEETs consist of a single THB and function as dimers (Xu et al. 2014). Eukaryotic SWEETs have seven transmembrane helices forming two THBs, an N-terminal bundle (TM1–3, THB1) and a C-terminal bundle (TM5–7, THB2). TM4 joins them as an inversion linker that orients THB2 parallel to THB1, recreating the arrangement of the two protomers of a SemiSWEET dimer (Tao et al. 2015; Han et al. 2017). How the two THBs came to be encoded in one gene is unresolved. In a phylogenetic tree of the separated THBs, Hu et al. (2016) found that THB1s group with THB1s and THB2s with THB2s, and the two THBs of one SWEET are therefore not each other’s closest relatives, as they would be after a recent tandem duplication; they proposed that eukaryotic SWEETs arose close to the last eukaryotic common ancestor by fusion of an archaeal and a bacterial SemiSWEET. Jia et al. (2017), comparing the number of transmembrane helices of SemiSWEETs and SWEETs across the kingdoms, suggested that duplication and fusion both contributed. Youkharibache et al. (2020), from sequence, structure and function across several α-helical membrane protein families, proposed instead intragenic duplication of protodomains followed by pseudo-symmetric assembly. All three accounts rest on protein sequence or structure, in which the signal of an event this old has been eroded.

Here we address the question from the gene rather than the protein, using intron phase as a record of ancestry. Intron phases have long been used to study how genes are assembled from exons and how exon–intron structures evolve (Patthy 1987; Long and Deutsch 1999), and in one transporter family, the mitochondrial carriers, conserved intron positions include positions related by the threefold symmetry of the protein (Monné et al. 2023). Gene structure has not, however, been used to ask how the SWEET architecture arose.

A spliceosomal intron interrupts the coding sequence at one of three points relative to the reading frame, and that offset is its phase: a phase-0 intron falls between two codons, a phase-1 intron after the first base of a codon and a phase-2 intron after the second (fig. 1a). Phase is a property of the gene, not of the protein: two genes encoding the same protein can carry introns of different phases, and nothing in the folded protein records which.

**Fig. 1.**
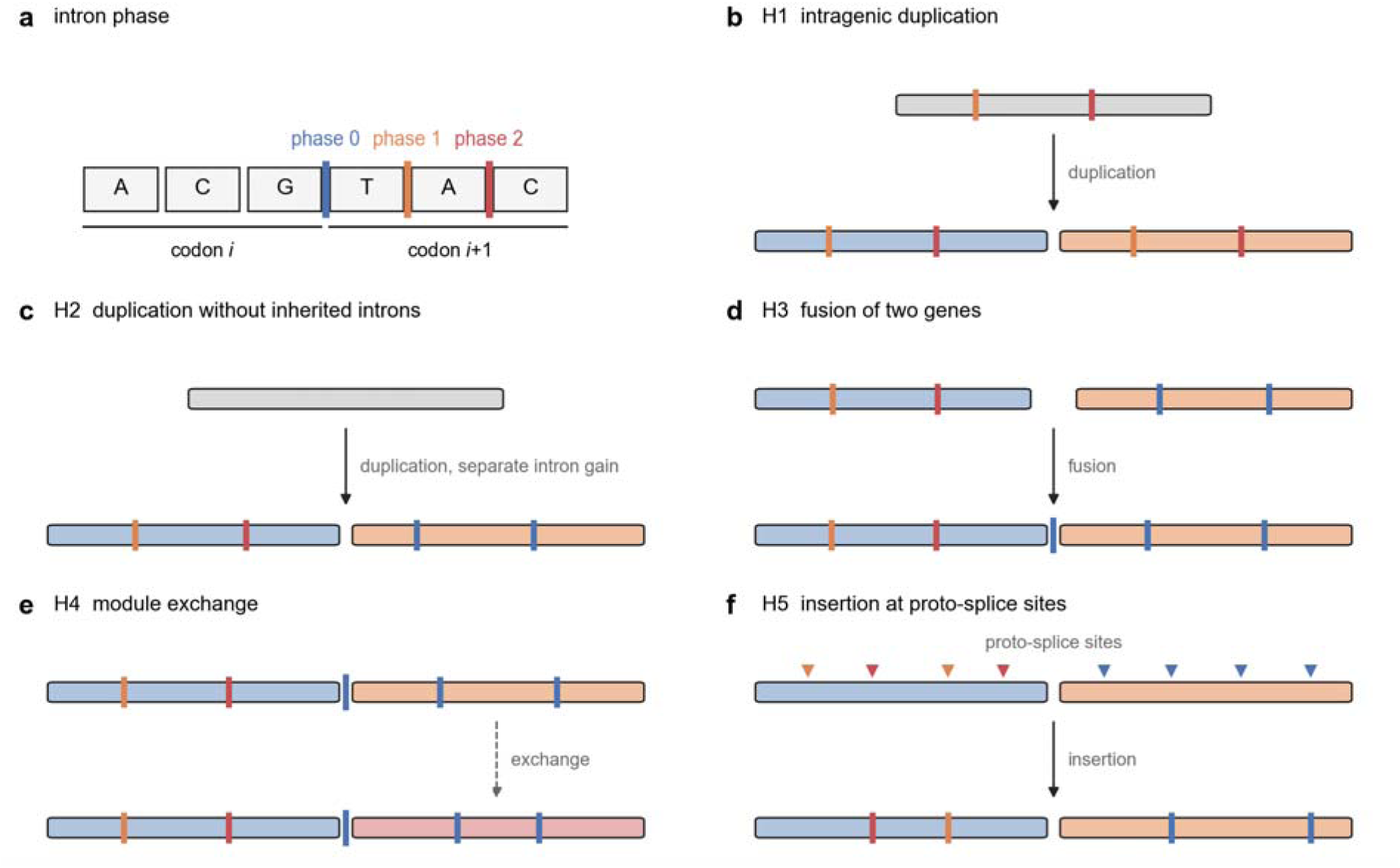
Each hypothesis for the assembly of the SWEET gene predicts a different intron pattern. **(a)** Intron phase: the position of an intron relative to the reading frame, between two codons (phase 0) or after the first or second base of a codon (phases 1 and 2). **(b)** H1, intragenic duplication: the two copies inherit the same intron positions and phases. **(c)** H2, duplication without inherited introns, drawn for an intronless gene whose halves gain introns separately: no position is shared. **(d)** H3, fusion of two genes that already carried introns: each half keeps its own register, and the join can carry an intron. **(e)** H4, exchange between genes of a module flanked by phase-0 introns, which yields paralogues of mosaic ancestry (pink). **(f)** H5, insertion at proto-splice sites (triangles, colored by the phase an intron inserted there would have): the register follows the present-day coding sequence. THB1, blue; THB2, orange; intron phases 0, 1 and 2, blue, orange and red. **Alt text:** Six schematic panels. Panel a shows two codons as boxes of three bases with colored cuts between the codons (phase 0, blue) and after the first or second base (phase 1, orange; phase 2, red). Panels b to f each show a gene as a bar with colored intron cuts, before and after an arrow. In b, one gene is duplicated and both copies carry the same cuts. In c, a gene with no cuts is duplicated, and each copy gains its own cuts, orange and red in one and blue in the other. In d, two different genes, one with orange and red cuts and one with blue cuts, are joined, with a blue cut at the join. In e, a module flanked by blue cuts moves from one gene to another. In f, triangles above the bars mark sites where introns can insert, and the introns later sit at those sites.

Once an intron is in place, its phase rarely changes. An intron can change phase only by sliding, both splice sites moving by one or two nucleotides in the same direction, which alters the encoded protein at the junction unless the flanking sequence happens to be repeated. Sliding is rare: among 28,256 introns of four closely related *Cryptococcus* species, Roy (2009) found no clear case, and earlier surveys found most reported cases to be artifactual, with no excess of nearby intron positions beyond introns one nucleotide apart (Stoltzfus et al. 1997; Rogozin et al. 2000; Sverdlov et al. 2005). The phase composition of a gene changes instead through intron turnover, the loss of existing introns and the gain of new ones. Intron positions, and with them their phases, are shared between animals, plants and fungi (Rogozin et al. 2003; Roy and Gilbert 2006), and parallel gain can account for only a small fraction (5–10%) of the positions that distant eukaryotes share (Sverdlov et al. 2005). An intron position with its phase is therefore a discrete, heritable character, and it can report the gene an intron was inherited from long after the protein sequence has diverged beyond recognition.

The SWEET family suits this approach: its genes encode two homologous modules, and annotated genomes are available for hundreds of species across the eukaryotes. Previous analyses of SWEET gene structure counted introns or exons per gene (Hu et al. 2016; Hu et al. 2018) and at most matched corresponding exons between genes (Hu et al. 2018); none placed introns in a common alignment or reported their phases.

Because phase is inherited, the two halves of a SWEET gene may retain evidence of how they came to share one reading frame. We considered five hypotheses (fig. 1b–f). (i) **H1**, intragenic duplication of an intron-bearing ancestral gene: the copy inherits the original introns, and the two halves share intron positions and the phases at them (fig. 1b). (ii) **H2**, duplication without inherited introns: either the duplicated gene was intronless, as prokaryotic SemiSWEET genes are, and each half gained introns afterward, or every inherited intron was later lost and replaced; nothing is shared, as under fusion (fig. 1c). (iii) **H3**, fusion of two genes that had each already acquired introns: neither position nor phase is shared, each half keeps the register of its own ancestor, and the join itself can carry an intron (fig. 1d). (iv) **H4**, a register maintained because the module is still exchanged between genes: a module flanked by introns of the same phase can be inserted, duplicated or deleted by intronic recombination without disrupting the reading frame, the classical precondition for exon shuffling (Patthy 1987); H4 predicts paralogues of mosaic ancestry and unequal constraint on the two halves (fig. 1e). (v) **H5**, a register written in the coding sequence: under the proto-splice site model, introns insert preferentially at short exonic motifs (Dibb and Newman 1989), and a half offering few phase-0 sites would show a phase bias without any historical cause (fig. 1f).

To distinguish these hypotheses, we mapped the positions and phases of SWEET introns onto protodomain coordinates, beginning with *Arabidopsis thaliana* and extending to every land-plant genome we could score. We reduced the pattern to the intron positions that carry it, searched for those positions in green algae, opisthokonts and other eukaryotic lineages that took no part in defining them, dated them with a model of intron gain and loss, and calibrated the measurement on protein families whose origin is known. The two halves carry opposite registers, inherited from a gene that already carried introns in both halves in the last eukaryotic common ancestor.

## Results

### The two halves of the Arabidopsis SWEET genes carry introns of opposite phase

*A. thaliana* has 17 SWEET genes (Chen et al. 2010) and the best-curated gene models of any plant. For each gene we took the TAIR10 representative model and computed, for every intron, the coding position it interrupts and its phase (fig. 2a; Supplementary Table S1). All but one carry introns; AtSWEET6 is intronless. Assigning each intron to THB1, THB2 or the region between them by the PF03083 envelopes places 65 introns inside a protodomain and 14 outside.

**Fig. 2.**
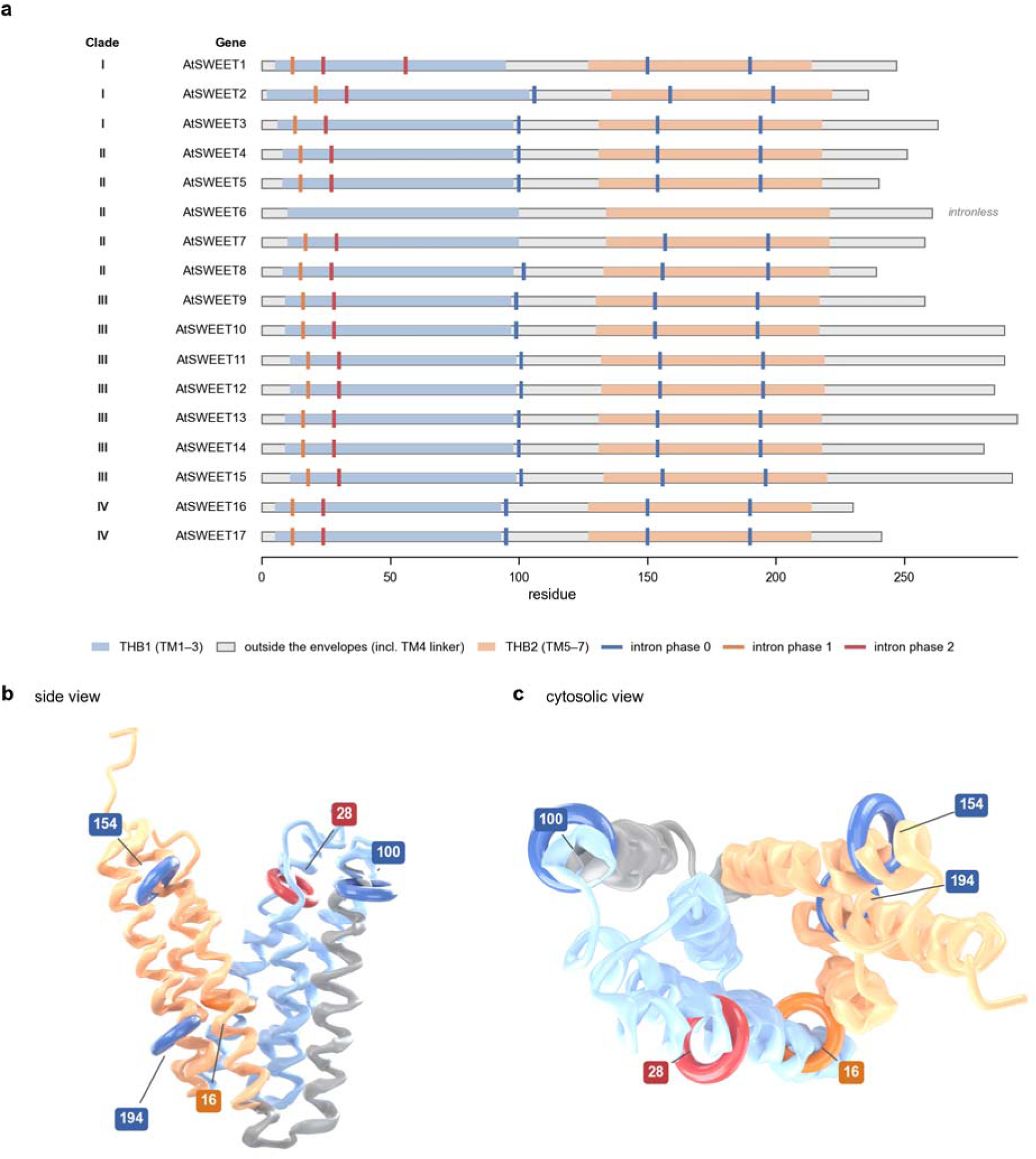
The two protodomains of the *Arabidopsis* SWEET genes carry introns of opposite phase. **(a)** Intron positions and phases in the 17 *A. thaliana* SWEET genes, ordered by clade (I–IV; Chen et al. 2010) and gene number. Bars, protein; shaded, PF03083 envelopes of THB1 and THB2. **(b, c)** Structure of AtSWEET13 (PDB 5XPD; Han et al. 2017), side and cytosolic views, colored by envelope (THB1, residues 10–98; TM4 inversion linker, 99–131; THB2, 132–218). Rings mark the five introns at the residues they interrupt, colored by phase. Intron positions are listed in Supplementary Table S1. **Alt text:** Panel a is a horizontal map of the 17 Arabidopsis SWEET genes, one row each, grouped by clade, with the clade numeral in black beside each gene name. Each row is a bar for the protein, shaded blue over the first THB and orange over the second, with ticks for introns colored by phase: orange and red ticks in the first THB, blue ticks in the second and between the THBs. Panels b and c are ribbon renderings of the AtSWEET13 structure seen from the side and from the cytosol, first THB blue, linker gray, second THB orange, with colored rings labeled by residue number where the five introns fall.

The two protodomains carry introns of opposite phase. The 33 introns in THB1 comprise 16 of phase 1 and 17 of phase 2, and none is phase 0; all 32 introns in THB2 are phase 0, as are the 14 introns outside the protodomains (fig. 2a). We call this complete separation of phases between the two protodomains the phase dichotomy, and the dichotomy together with the phase-0 intron at the boundary between the protodomains the intron-phase register.

The register is shared across the family. Of the 16 intron-containing genes, 14 carry the same phase series, 1-2-0-0-0 along the coding sequence, and the two that differ (AtSWEET1, 1-2-2-0-0; AtSWEET7, 1-2-0-0) still keep phase 0 out of THB1 and every other phase out of THB2. The 14 genes span all four SWEET clades (Chen et al. 2010), and the pattern was therefore already present in their common ancestor. The two protodomains share no intron position (three positions in THB1 and two in THB2), as H2 and H3 predict and H1 does not, but with so few positions this comparison has little power; we quantify that limit below on families of known origin.

The boundary between the protodomains carries an intron of its own. In AtSWEET13 it interrupts residue 100, two residues past the end of the THB1 envelope, within the TM4 inversion linker, and it is phase 0 (fig. 2a–c): the boundary read from the gene and the boundary defined by the protein fold coincide. Because the linker and all of THB2 are interrupted only by phase-0 introns, THB2 is a phase-symmetric module, which could in principle be transferred without disturbing the reading frame of the flanking sequence; THB1 could not.

The phases do not depend on one annotation. They are identical in the TAIR10, Araport11 and NCBI RefSeq gene models, only one of 11 annotated alternative isoforms places an intron out of register, and the splice sites of the junction introns carry no segregating variant among the 1,135 accessions of the 1001 Genomes panel (1001 Genomes Consortium 2016), as expected of functional splice sites (Supplementary Tables S2 and S3).

### The same register holds across 146 land-plant genomes

We screened every distinct species in Ensembl Plants release 63, together with the gymnosperm, hornwort, fern and zygnematophyte genomes it does not carry, with one pipeline and unchanged parameters (Materials and Methods). Of 160 genomes attempted, 156 could be scored, and 146 of them are land plants (Supplementary Table S4).

Across the 146 land-plant genomes, from liverworts to eudicots, phase-0 introns are rare in THB1 and almost the only introns in THB2 (Table 1; fig. 3), and the two distributions do not overlap in any taxonomic group. The register is not absolute at the level of individual introns: 96 of the 6,572 THB1 introns are phase 0. Whether these exceptions weaken the register depends on where they fall, which the next section examines (Supplementary Table S5).

**Fig. 3.**
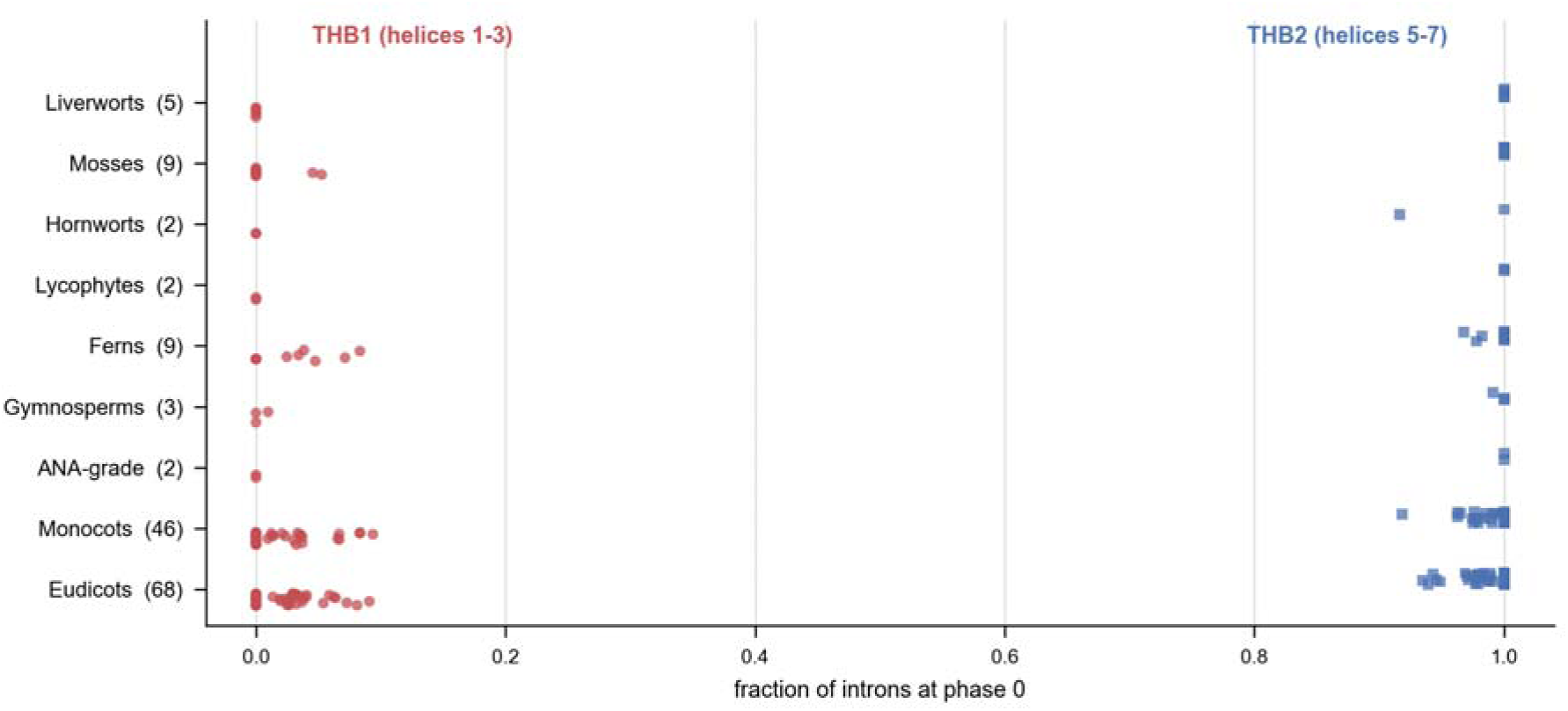
Across 146 land-plant genomes, phase 0 is rare in THB1 and nearly universal in THB2. Each genome contributes two points: the phase-0 fraction of its THB1 introns (red circles) and of its THB2 introns (blue squares). Genomes are grouped by taxon (number of genomes in brackets) and jittered vertically. Group totals are in Table 1 and per-genome counts in Supplementary Table S4. **Alt text:** A horizontal axis from 0 to 1, the fraction of introns at phase 0, with one row per land-plant group. Each genome contributes a red circle for the first THB, clustered near 0, and a blue square for the second THB, clustered near 1. The middle of the axis is empty in every row.

**Table 1.** Intron phase in the two protodomains of 146 land-plant genomes.

| **Group** | **Genomes** | **SWEET genes** | **THB1 introns (phase 0 / total)** | **THB2 introns (phase 0 / total)** |
|---|---|---|---|---|
| Liverworts | 5 | 25 | 0 / 45 | 50 / 50 |
| Mosses | 9 | 84 | 2 / 151 | 167 / 167 |
| Hornworts | 2 | 12 | 0 / 20 | 20 / 21 |
| Lycophytes | 2 | 40 | 0 / 46 | 76 / 76 |
| Ferns | 9 | 209 | 10 / 351 | 413 / 417 |
| Gymnosperms | 3 | 101 | 1 / 174 | 198 / 199 |
| ANA-grade angiosperms | 2 | 20 | 0 / 39 | 40 / 40 |
| Monocots | 46 | 1,590 | 33 / 2,636 | 2,946 / 2,971 |
| Eudicots | 68 | 1,625 | 50 / 3,110 | 3,174 / 3,202 |
| All land plants | 146 | 3,706 | 96 / 6,572 | 7,084 / 7,143 |

Note.—3,706 SWEET genes. Phase 0 accounts for 96 of 6,572 THB1 introns (1.5%) and 7,084 of 7,143 THB2 introns (99.2%). Species-level counts, assemblies and sources are in Supplementary Table S4.

### The register reduces to five ancestral intron positions

An intron is the wrong unit for inferring inheritance: introns at the same position in a wheat and a *Marchantia* SWEET gene may record one ancestral event rather than two. The relevant unit is the set of distinct positions the ancestral gene carried. We therefore placed every intron on PF03083 match-state coordinates, which are invariant to insertions and deletions, so that match state 7, for example, is the same position of the fold in every genome. Of the 13,829 protodomain introns, 13,516 fall in a match column and resolve into 88 distinct positions (Supplementary Table S6).

These positions do not form a continuum. A position shared by many genomes is likely to be old, because the simplest explanation for an intron at the same position in distantly related species is inheritance from a common ancestor; we call the number of genomes carrying a position its depth. Ranked by depth, the five deepest positions are present in 146, 146, 146, 146 and 111 genomes and the sixth in eight (Table 2). This gap of more than an order of magnitude separates the two groups without an arbitrary threshold. Neither the coordinates nor the depths carry information about phase, and the set of five ancestral positions was defined before phase was examined.

**Table 2.** The five ancestral intron positions of the land-plant SWEET genes.

| **Protodomain** | **Match state** | **Phase** | **Depth (genomes)** | **Introns** | **Introns breaking the register** |
|---|---|---|---|---|---|
| THB1 | 7 | 1 | 146 | 2,802 | 1 |
| THB1 | 19 | 2 | 146 | 3,287 | 0 |
| THB1 | 51 | 2 | 111 | 259 | 1 |
| THB2 | 23 | 0 | 146 | 3,554 | 6 |
| THB2 | 63 | 0 | 146 | 3,441 | 1 |
| 83 shallower positions | — | — | 1 to 8 | 173 | 80 |

Note.—Positions are PF03083 match states. Depth is the number of the 146 land-plant genomes carrying an intron at the position. An intron breaks the register if it is phase 0 in THB1 or of any other phase in THB2. The last row summarizes the remaining positions, none present in more than eight genomes. All positions are listed in Supplementary Table S6.

Phase at these five positions is close to invariant. An intron breaks the register if it is phase 0 in THB1, or of any phase other than 0 in THB2. The five ancestral positions carry 13,343 introns, of which nine break the register; the 83 shallower positions, none present in more than eight genomes, carry 173 introns, of which 80 break it. Violations are thus about 700-fold rarer at the ancestral positions. The difference holds whatever the unit of counting: distinct positions (one-sided Fisher exact P = 0.028), a threshold-free ranking of all 88 positions by depth (Mann–Whitney P = 0.0027) and one observation per genome and position (odds ratio 68, 95% CI 32–159), under three estimators and at every placement of the depth threshold (Supplementary Fig. S1; Supplementary Table S7). The contrast also survives the removal of likely annotation errors, such as single-genome positions and non-canonical splice sites (odds ratio 50 per genome and position, 95% CI 20–143; Mann–Whitney P = 0.0031), although with fewer positions the position-level test cannot fall below P = 0.072 (Supplementary Table S7).

This is the pattern H2 and H3 predict and H4 does not. Introns gained after the arrangement was established have no register to inherit, and because new introns are biased toward phase 0 without excluding phases 1 and 2 (Qiu et al. 2004), they should break it often, as the shallow positions do, whereas a constraint acting on phase in present-day genes would affect positions of every age alike. Given the genome-wide phase-0 frequency in *A. thaliana*, five positions with this pattern have a probability of 0.026, which describes one inherited configuration and is not a P value. A comparable dichotomy arises in 30 of 808 (3.7%) *A. thaliana* genes matched to the SWEETs for length and intron number (fig. 4). What distinguishes the SWEETs is that one gene family has kept this configuration across the land plants, and that its boundary coincides with a protodomain boundary defined independently by the protein structure.

**Fig. 4.**
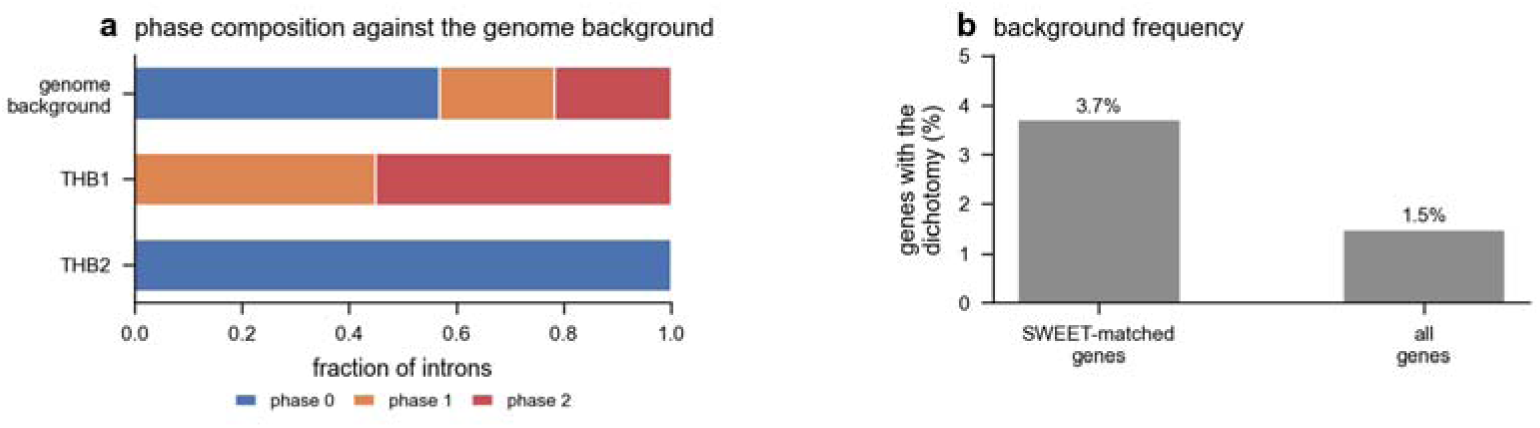
A complete phase dichotomy between the two halves of a gene is rare in the *A. thaliana* genome. **(a)** Phase composition of THB1 and THB2 introns across the land-plant genomes, against the genome-wide background of *A. thaliana* (237,739 introns). **(b)** Fraction of genes showing a comparable dichotomy when the coding sequence is split at its midpoint, for genes matched to the SWEETs (coding sequence 600–900 nt, four to six introns) and for all *A. thaliana* genes. **Alt text:** Panel a is three stacked bars of intron phase, for the Arabidopsis genome background (about 57% phase 0), the first THB (no phase 0) and the second THB (all phase 0). Panel b is two gray bars giving how often a comparable split arises by chance: 3.7% of SWEET-matched genes and 1.5% of all genes.

### Three of the ancestral positions predate the divergence of plants and animals

Depth within the land plants shows only that the ancestral positions are older than the land plants. A direct test asks whether the same positions, with the same phases, occur in genomes that took no part in defining them. We mapped the introns of 28 opisthokont genomes onto the same match-state coordinates, defined from the land plants and applied without modification: 24 animals from 10 phyla, the choanoflagellate *Salpingoeca rosetta*, the filasterean *Capsaspora owczarzaki*, the ichthyosporean *Sphaeroforma arctica* and the chytrid fungus *Batrachochytrium dendrobatidis*, together 313 placed introns in 14 lineages (Supplementary Table S8).

The depth distribution separates as sharply as in the land plants: four positions occur in 26 to 27 of the 28 genomes and the next in six: any threshold between 40% and 90% of the sample returns the same four. Three of them are positions of the land-plant ancestral set (THB1 match state 19 at phase 2, THB2 match state 23 at phase 0, THB2 match state 63 at phase 0), and all 202 opisthokont introns at these three positions carry the phase the position carries in land plants. The introns sit on the column itself: of the opisthokont introns within four match states of a shared position, 202 of 206 fall exactly on it. The remaining opisthokont position, THB1 match state 45, is never occupied in land plants: the two groups are not simply confined to the same few columns.

The correspondence is unlikely by chance under three null models. Drawing the opisthokont positions uniformly from the 174 (protodomain, match state) slots of the profile gives P = 4.6 × 10□□ for three or more coincidences. Drawing them only from the 88 slots that land plants are ever seen to use gives P = 3.6 × 10□□, and weighting each column by the proto-splice motifs its sequence offers gives P = 2 × 10□□. The three shared positions persist when each of the 14 opisthokont lineages is removed in turn (Supplementary Table S8).

Shared positions can also arise by parallel gain (Sverdlov et al. 2005). A position that recruits introns repeatedly should carry the sequence motif that recruits them, yet two of the three shared positions carry it in no animal intron. Pooled across the animals, the motif is no more frequent at the shared positions (17 of 191) than at the other animal introns in the same genes (13 of 103; one-sided Fisher exact P = 0.89). Parallel gain therefore does not explain the sharing.

Three of the five ancestral positions, with their phases, were therefore present in the common ancestor of Archaeplastida and Opisthokonta. Because the shared positions lie in both protodomains, that ancestor already carried the two-THB gene, with introns in both halves. The ancestral set is a record of the gene’s early history, not of a later reorganization of its introns.

### Two of the shared positions recur across the eukaryotic tree

Hu et al. (2016) found two-THB SWEETs in every eukaryotic supergroup but only single-THB SemiSWEETs in prokaryotes, and inferred that SWEETs were present in the last eukaryotic common ancestor. A census of 16,072 PF03083 proteins from 2,823 species in UniProtKB confirms that distribution: all 40 archaeal proteins and 1,203 of the 1,204 bacterial ones carry one THB, whereas two-THB proteins are the majority in each of the 11 eukaryotic lineage groups (fig. 5; Supplementary Table S9; Supplementary Fig. S2). Of the eight Asgard archaea with a complete genome, which the census lacks, seven encode no homologue, including the two Hodarchaeales, the order closest to the eukaryotes (Eme et al. 2023), and one a single THB (fig. 5). Presence alone cannot, however, tell inheritance from horizontal transfer, which Hu et al. (2016) considered for the fungal and oomycete SWEETs. If the two-THB gene was inherited from the last eukaryotic common ancestor, the ancestral positions should recur in the other supergroups too. We applied the same coordinates to 42 genomes of the remaining eukaryotic supergroups, chosen by a rule fixed before any intron was examined (Materials and Methods; Supplementary Table S8).

**Fig. 5.**
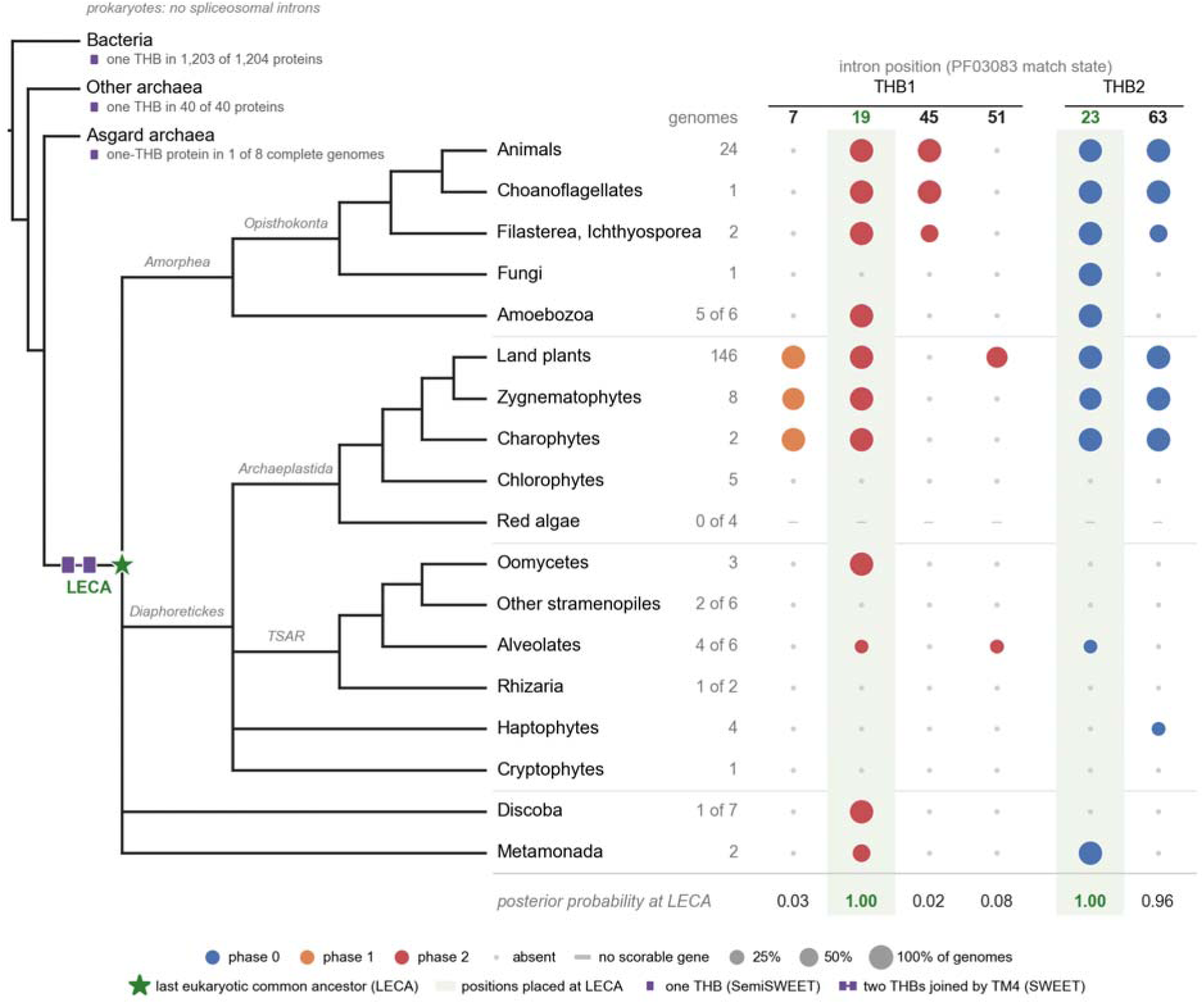
Two ancestral intron positions recur, at their land-plant phases, across the eukaryotic tree and were most likely present in its last common ancestor. Left, relationships of the eukaryotic groups sampled (after Burki et al. 2020), with the base unresolved; the star marks the last eukaryotic common ancestor (LECA), drawn at the base because the root is uncertain. At top left, the prokaryotes, rooted as in the two-domain tree, with the eukaryotes beside the Asgard archaea (Eme et al. 2023); the two-THB glyph on the branch leading to LECA marks where the two-THB gene most likely arose. Right, for each of six positions (protodomain and PF03083 match state), a dot colored by the phase of the introns there, its area proportional to the share of the group’s genomes that carry an intron at the position; small gray dot, absent; dash, no genome with a scorable gene. Genomes, the number with a placed protodomain intron (of the number attempted), the denominator of each share. Bottom row, the posterior probability that the position was present at LECA under the best-fitting model of intron gain and loss, with the root drawn as here. Shaded, with green numbers, THB1 match state 19 and THB2 match state 23, whose posterior stays at or above 0.8 under every model with rate variation among positions. Shares include six genomes whose SWEET introns lie in one protodomain only; the counts are in Supplementary Table S8. Prokaryotic genes carry no spliceosomal introns; the note under each prokaryote gives the number of THBs of its SWEET homologues: for the bacteria and the other archaea, the PF03083 proteins of the UniProtKB census; for the Asgard archaea, absent from the census, the proteins of their eight complete genomes, two of them of the Hodarchaeales, the order closest to the eukaryotes; the one homologue found, in *Candidatus* Lokiarchaeum ossiferum, scores higher against the sister family PQ-loop. Data are in Supplementary Tables S6, S8 and S9. **Alt text:** On the left, a tree of eukaryotic groups with an unresolved base marked by a green star labeled LECA, joining Amorphea (animals, choanoflagellates, filastereans and ichthyosporeans, fungi, amoebozoans), Diaphoretickes (land plants, zygnematophytes, charophytes, chlorophytes, red algae, oomycetes, other stramenopiles, alveolates, rhizarians, haptophytes, cryptophytes) and two excavate groups (Discoba, Metamonada). On the right, a grid of six intron positions with a dot per group: colored by phase, its size growing with the share of the group’s genomes that carry the position, a small gray dot where absent, a dash where no genome could be scored. Two shaded columns with green headings, THB1 position 19 (red, phase 2) and THB2 position 23 (blue, phase 0), carry dots in most groups: large ones in land plants, animals and amoebozoans, smaller ones in alveolates and metamonads. At the top left, next to the root, three prokaryotic branches end in labels: bacteria, other archaea and Asgard archaea, beside which the eukaryotes branch. From there the eukaryotic stem, carrying a small purple glyph of two joined boxes for the two-THB gene, runs to LECA. The prokaryotes have no dots, because their genes carry no spliceosomal introns; a note with a one-box glyph under each label states instead that the SWEET homologues have one THB: a protein in 1 of 8 complete Asgard genomes, 40 of 40 archaeal proteins and 1,203 of 1,204 bacterial proteins. Below the grid, a row gives for each position the posterior probability that it was present at LECA: 0.03, 1.00, 0.02, 0.08, 1.00 and 0.96, the two values of 1.00 in green under the shaded columns.

Of the 42 genomes, 17, in seven supergroups, carry a two-THB SWEET gene with introns in both protodomains; 17 carry no such gene, among them every trypanosomatid, every red alga, *Tetrahymena* and *Plasmodium*, and the other eight carry introns in at most one protodomain (fig. 5). Two of the three positions that land plants share with the opisthokonts recur in these genomes. THB1 match state 19 carries a phase-2 intron in all five amoebozoan genomes and in the metamonad *Anaeramoeba ignava*, the ciliate *Blepharisma stoltei* and the oomycetes *Phytophthora infestans* and *P. sojae*; THB2 match state 23 carries a phase-0 intron in all five amoebozoans and in the metamonad *Anaeramoeba ignava* and the chromerid *Vitrella brassicaformis*. Among the genomes with introns in one protodomain only, the same positions occur in the discobid *Acrasis kona*, the oomycete *Phytophthora ramorum* and the metamonad *Paratrimastix pyriformis*. All 28 introns at the two positions carry the land-plant phase, and in the amoebozoans all 18 introns within four match states of them fall exactly on the column (Supplementary Table S8).

Two checks support these placements. Aligned without the profile, by MAFFT L-INS-i (Katoh and Standley 2013) with the 17 *A. thaliana* SWEETs, all 29 protist introns at the three shared positions fall in the column that holds the 16 *A. thaliana* introns at that position. Public RNA-seq reads (O’Cathail et al. 2025) span the predicted splice junction of 18 of them, in 11 species: all five amoebozoans, the oomycetes *Phytophthora infestans*, *P. ramorum* and *P. sojae*, the chromerid *Vitrella brassicaformis*, the discobid *Acrasis kona* and the metamonad *Paratrimastix pyriformis*. The other genes yielded too few reads to test (at most three at an exon control), except one *Dictyostelium discoideum* gene whose junction has one read against 19 at its exon control; *Blepharisma stoltei* has no public RNA-seq (Supplementary Table S8).

The correspondence is clearest in the five amoebozoan genomes, which carry only seven distinct positions, two of them land-plant ancestral positions (P = 0.013 with positions drawn uniformly from the profile; P = 0.015 drawing only from the slots land plants use). Pooled over the 15 genus representatives with introns in both protodomains, the overlap is not significant (3 of 57 positions; P = 0.20), because the intron-rich alveolates carry many positions of their own, and the observations in metamonads, alveolates and discobids rest on one or two introns each.

THB1 match state 19 at phase 2 and THB2 match state 23 at phase 0 therefore occur in Amorphea (opisthokonts and amoebozoans), in groups that may together form Diaphoretickes (land plants, alveolates and oomycetes), and in two excavate genomes (fig. 5). If the uncertain root of the eukaryotic tree (Burki et al. 2020) lies among the excavates (Al Jewari and Baldauf 2023), the positions span it only through *Anaeramoeba ignava* and *Paratrimastix pyriformis*, on one or two introns each, of which only the *Paratrimastix* intron has RNA-seq support. We therefore fitted a model of intron gain and loss with rate variation among positions (Csűrös 2008; Csűrös et al. 2011) to the 122 positions observed in the 18 lineages of figure 5, with branch lengths in time (Kumar et al. 2022) and three placements of the root. The posterior probability that a position was present in the last eukaryotic common ancestor is 1.00 for both positions under each root, and at most 0.08 for the other three positions of figure 5. It stays at or above 0.98 and 0.82 under every model with rate variation, all of which fit better than those without, and in simulations every position with a posterior above 0.9 was present at the root. THB2 match state 63 reaches 0.94–0.96, but only 0.02–0.04 with equal branch lengths. The two positions, and the two-THB gene that carries them in its two halves, were therefore most likely present in the last eukaryotic common ancestor (fig. 5; Supplementary Table S8).

### The ancestral set is present in charophyte algae and has been replaced in chlorophytes

Within the green lineage, the same coordinates show when the ancestral set was in place. The algal SWEET genes carry 42 introns in six chlorophytes and 14 in two charophytes. No chlorophyte intron occupies a land-plant ancestral position, whereas 11 of the 14 charophyte introns do, all at the phase the position carries in land plants. Counted over distinct positions, 4 of 7 charophyte positions are ancestral against 0 of 20 chlorophyte positions (one-sided Fisher exact P = 0.002), and four of the five ancestral positions are present in both *Klebsormidium nitens* and *Chara braunii* (Supplementary Table S6).

The chlorophytes carry intron positions of their own, and those positions show no register: at the positions shared by two or more chlorophyte genomes, 11 of 17 THB1 introns and 7 of 9 THB2 introns are phase 0. Position and phase are thus transmitted as faithfully in chlorophytes as in land plants; what differs is the ancestral gene each position descends from. The chlorophyte sample is, however, the thinnest in the study, 20 positions from 42 introns in six genomes, none present in more than five; the absence of a register there is weak evidence of absence, and the dating rests on the other eukaryotes.

The junction intron is older than the dichotomy. A junction intron is present in all 146 land-plant genomes, and 2,484 of their 2,508 junction introns are phase 0; among the algae, a phase-0 junction intron is present in both charophytes and in three of the six chlorophytes. On the green-plant phylogeny of 43 genomes (fig. 6), the complete dichotomy occurs in none of the 11 algae and in 22 of the 32 land plants; the other ten land plants depart from it by one to five introns (18 of their 971 introns), whereas the depletion of phase 0 from THB1 is already partial in the streptophyte algae.

**Fig. 6.**
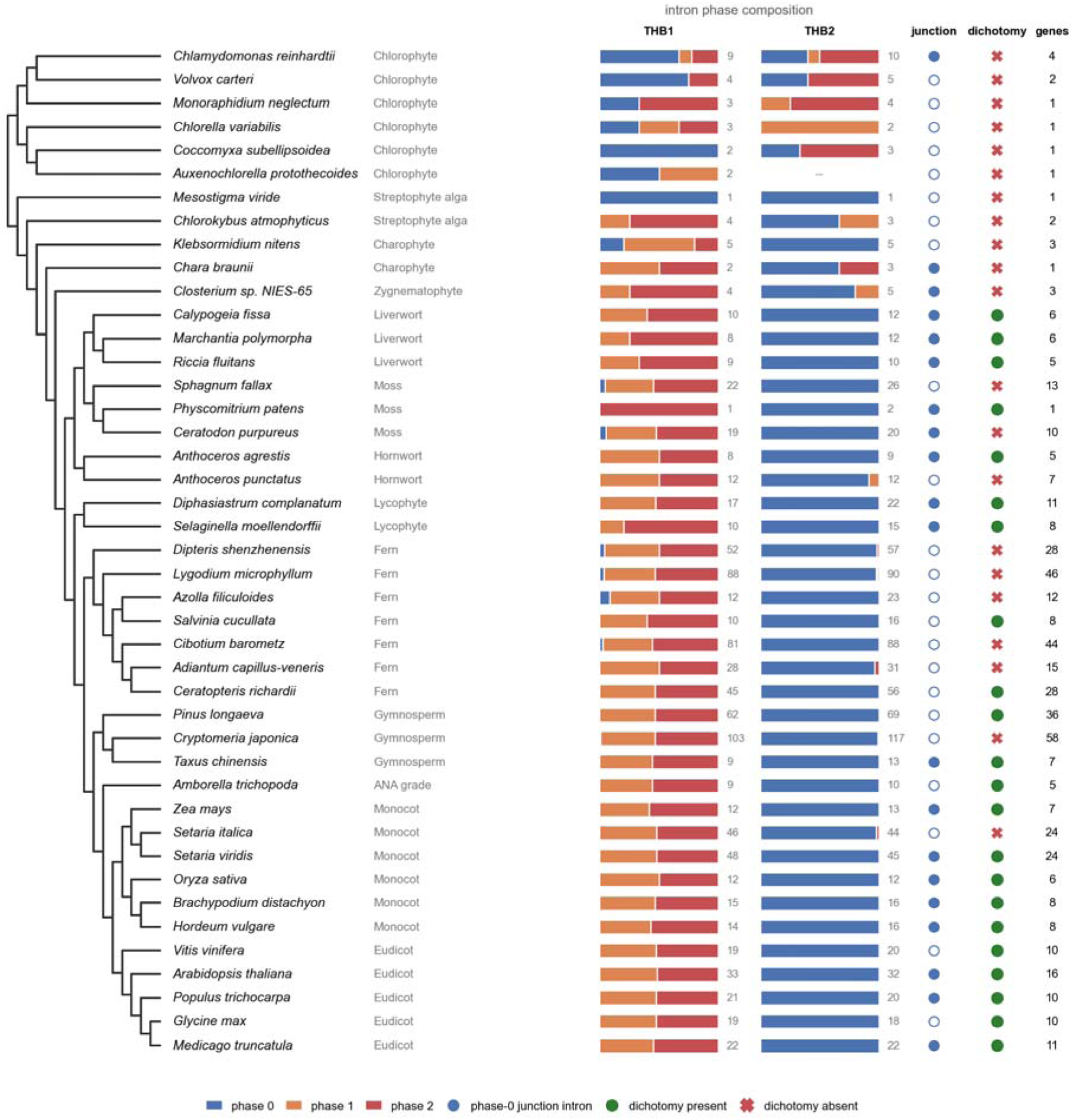
The complete dichotomy is confined to land plants, and the phase-0 junction intron is older. Cladogram of the green-plant genomes (topology from the One Thousand Plant Transcriptomes Initiative 2019 and Puttick et al. 2018; branch lengths not meaningful). Bars give the phase composition of THB1 and THB2 introns, with intron numbers at right; a dash marks a protodomain without introns. Junction: filled circle, every junction intron is phase 0; open circle, no junction intron or at least one not phase 0. Dichotomy: green circle, no phase-0 intron in THB1 and none other than phase 0 in THB2; red cross, at least one exception (ten land plants, by one to five introns each). Counts per genome are in Supplementary Table S4. **Alt text:** A cladogram of 43 green-plant genomes with species names. To the right of each tip, stacked bars give the phase composition of the first and second THB with intron counts, a circle marks whether every junction intron is phase 0, and a green circle or red cross marks whether the complete dichotomy holds. Land plants show orange and red first-THB bars and blue second-THB bars; chlorophytes show mixed colors and red crosses.

Taken alone, the absence of the dichotomy in chlorophytes would suggest that the ancestral set arose on the streptophyte stem. The other eukaryotes exclude that reading: the chlorophytes have turned their introns over and lost the record, whereas the charophytes kept four of the five positions through the same interval into the land plants, whose crown group a relaxed molecular clock places in the middle Cambrian to Early Ordovician (Morris et al. 2018).

### Outside the land plants, THB2 keeps its phase-0 register more consistently than THB1

To measure how far the phase asymmetry extends across the eukaryotes, we compared the phase composition of the two protodomains across the 14 lineages of Table 3: 191 genomes, 3,872 SWEET genes and 14,279 protodomain introns, from land plants, green algae, 18 invertebrates of nine phyla, six vertebrates, two *Phytophthora* oomycetes and *Dictyostelium discoideum*.

**Table 3.**
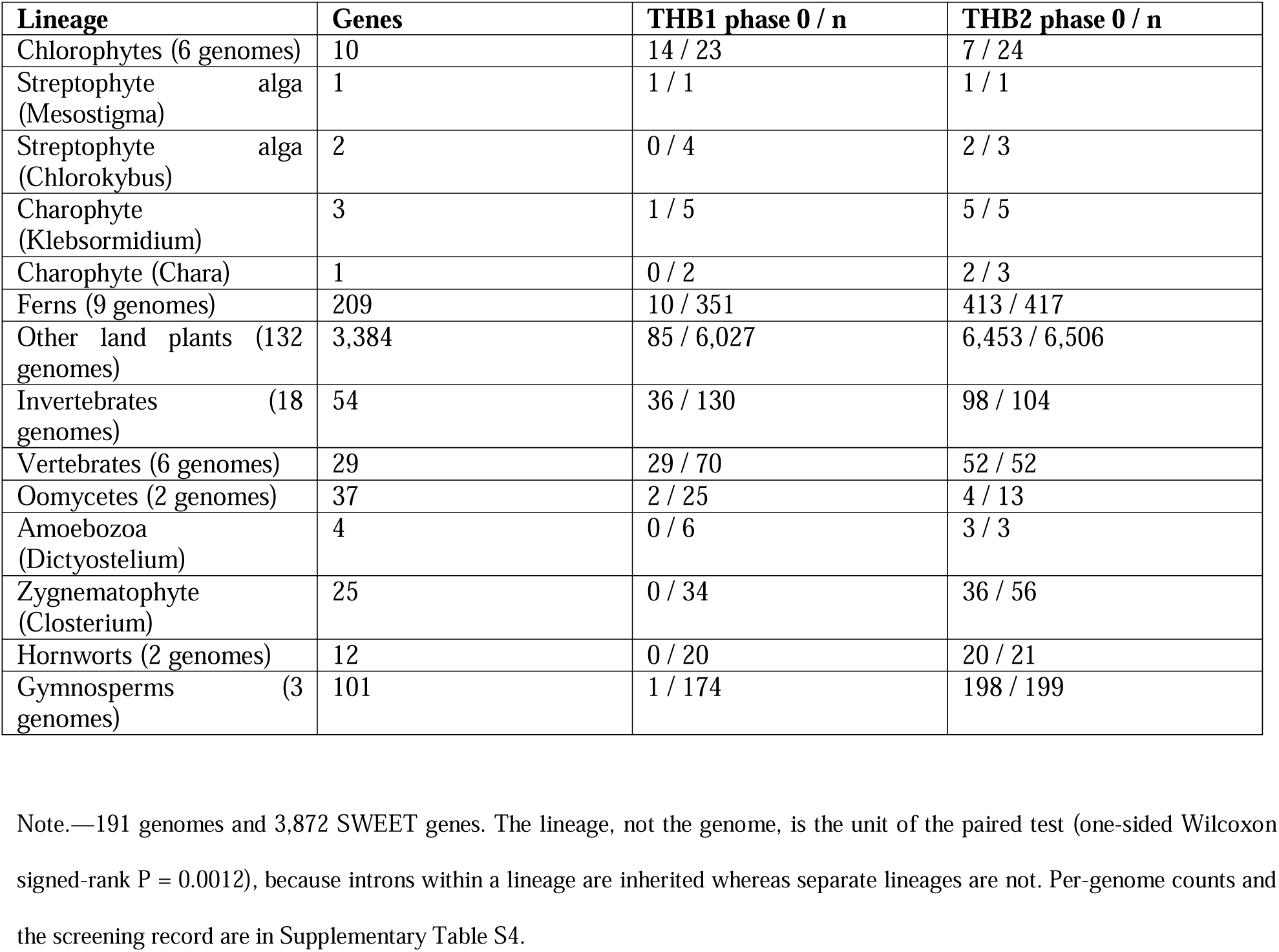
Intron phase in the two protodomains across 14 eukaryotic lineages.

THB2 keeps a strong phase-0 bias throughout (99.2% of introns in land plants, 100% in vertebrates and 94.2% in invertebrates), whereas the phase-0 fraction of THB1 falls from 61% in the chlorophytes through 17% in the streptophyte algae and charophytes to 1.5% in the land plants (Fisher exact P = 0.030 and P = 0.013 between the three levels).

With each lineage counted once, the phase-0 fraction is lower in THB1 than in THB2 in 12 of the 14 lineages (fig. 7a; one-sided paired Wilcoxon signed-rank P = 0.0012; sign test P = 0.0065). Lineages are tips of one tree rather than independent samples; we therefore also analyzed the paired difference of each of the 42 green-plant genomes of fig. 6 by generalized least squares under a Brownian covariance (fig. 7b): the mean difference is −0.43 ± 0.14 over all 42 genomes (one-sided P = 0.0018) and −0.69 ± 0.10 within the streptophytes (one-sided P = 1.7 × 10□□). No correction turns one inherited state into many independent observations, however, and these tests measure how widely the register has been retained rather than how often it arose.

**Fig. 7.**
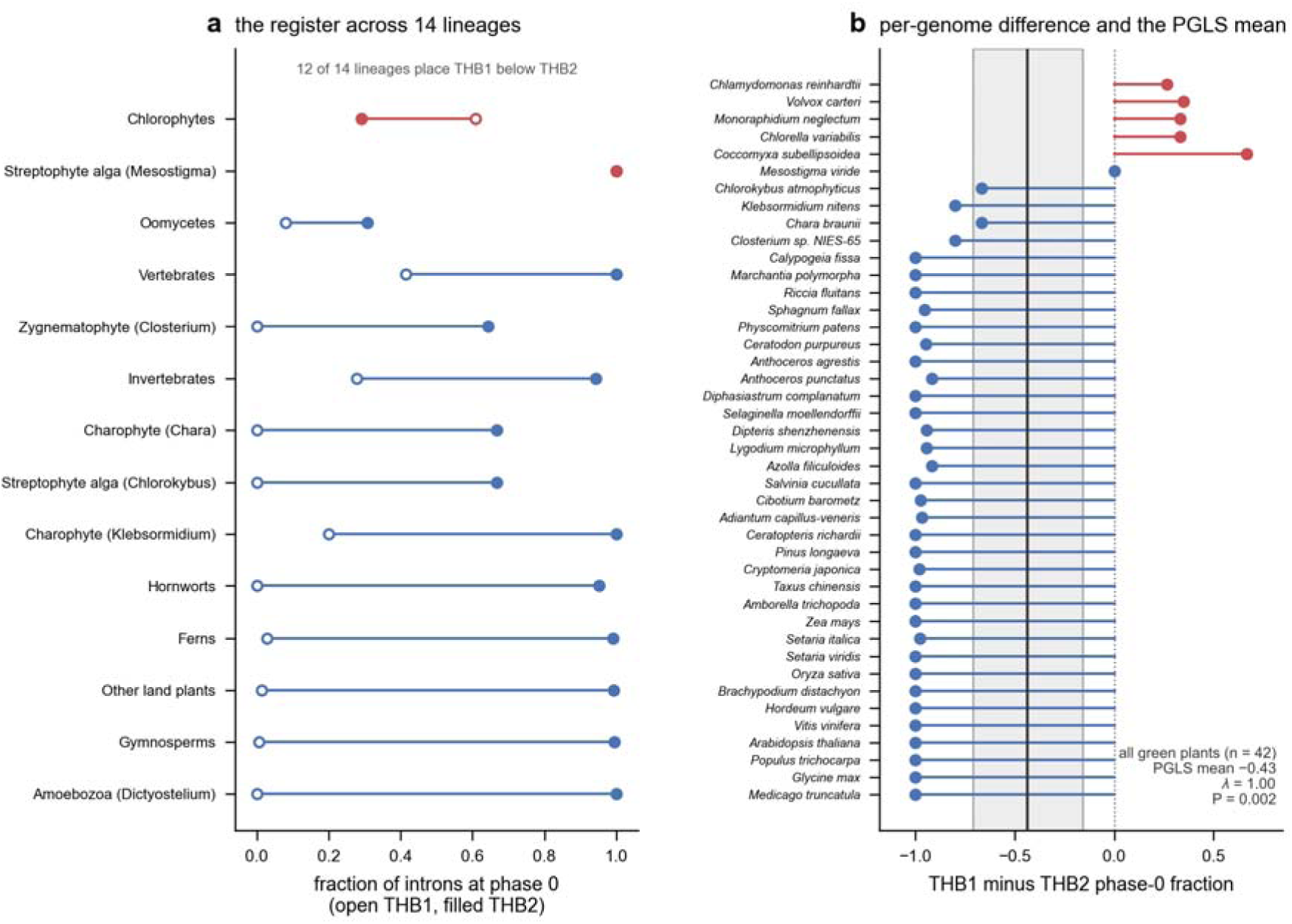
THB1 carries fewer phase-0 introns than THB2 in 12 of 14 eukaryotic lineages, also after correction for shared ancestry. **(a)** Phase-0 fraction of THB1 (open circle) and THB2 (filled circle) introns in each lineage of Table 3; red, lineages in which THB1 is not lower. **(b)** Paired difference (THB1 minus THB2) in each of the 42 green-plant genomes of fig. 6 that yields one, in tree order; vertical line and shaded area, mean and 95% interval from generalized least squares under a Brownian covariance with Pagel’s λ. All positive values are chlorophytes. **Alt text:** Panel a is a dumbbell plot of 14 eukaryotic lineages: an open circle for the first THB’s phase-0 fraction joined to a filled circle for the second THB’s. In twelve lineages the open circle lies to the left. Panel b plots, for each green-plant genome in tree order, the difference between the two THBs as a horizontal line from zero; the chlorophytes extend right, all others left, and a vertical line with a shaded interval marks the phylogenetically corrected mean.

In animals, the phase-0 introns assigned to THB1 are not at the ancestral positions. Of the 65 in the 24 animal genomes, 15 can be placed on the profile, and all 15 occupy its last match state, the C-terminal edge of THB1 at the boundary with TM4, where land plants carry their phase-0 junction intron just outside the envelope. At the deep THB1 position the animals share with land plants, match state 19, all 52 animal introns are phase 2 (Supplementary Table S8).

### Recombination, selective constraint and coding-sequence composition do not explain the register

H4 predicts two signatures, and neither is found. First, exchanging THBs among paralogues should give THB1 and THB2 discordant histories. Across all 3,081 pairs of 79 curated land-plant genes, however, the THB1 and THB2 distance matrices are congruent (Mantel ρ = 0.636, P = 5.0 × 10□□). Compared at equal length, halves of THB1 and of THB2 are correlated (ρ = 0.42 and 0.51) almost as strongly as the two halves of one THB (ρ = 0.55 and 0.57), and no gene pair departs from the relationship by more than four standard deviations, as recent exchange would require (Supplementary Table S10). Second, unequal constraint should make the two THBs evolve at different rates, yet across 31 *A. thaliana* paralogue pairs their nonsynonymous divergence is indistinguishable (median dN 0.282 against 0.309; paired Wilcoxon P = 0.74; Supplementary Table S11).

H5 would produce the register from present-day sequence alone. Under the proto-splice site model (Dibb and Newman 1989), introns insert preferentially at short exonic motifs, and a THB1 offering few phase-0 sites would carry few phase-0 introns without any history. Long and colleagues rejected the model as a genome-wide explanation of intron phase (Long et al. 1998; Long and Rosenberg 2000), although sites of intron gain show a proto-splice-like sequence preference (Qiu et al. 2004; Sverdlov et al. 2005); the model has not been tested on a phase bias confined to one region of one family. Counting only unoccupied sites, it predicts about 263 phase-0 introns in THB1; THB1 carries none of 456, and THB2 carries 495 of 502, a deviation of 4.1 standard deviations from the prediction (Supplementary Table S12). Match state 7 provides a sharper control: in THB1 it interrupts a glycine codon in 196 of 197 introns, whereas the same glycine in THB2 carries one intron across 262 land-plant genes. The same local sequence thus gives opposite outcomes in the two protodomains.

A last alternative is that any protein built from two repeats carries such an asymmetry. Of 28 candidate repeat families screened in the *A. thaliana* proteome, eight besides SWEET resolve the repeat as two separate envelopes. Counting each match-state position once, none of the eight shows a lasting asymmetry: across them the difference between the two repeats in phase-0 fraction has mean −0.15 (standard deviation 0.12), against −1.00 for SWEET, and PQ-loop, SWEET’s sister family in Pfam clan CL0141, shows none (Fisher exact P = 1.0; Supplementary Table S13; Supplementary Fig. S3). Because PQ-loop shares the fold, the register is not a property of the fold.

H1 should also leave the two halves with shared positions and phases, whereas H2 and H3 need not. No ancestral position of one protodomain has a counterpart in the other at more than trivial depth: the deepest counterpart is present in three of the 146 genomes, against 111 to 146 for the ancestral positions themselves. Seven match states are occupied in both protodomains somewhere in the screen, but in each case one of the two is present in seven genomes or fewer, the depth of recent gains, and the curated set has none (Supplementary Table S6). A protein-level test agrees: none of the 591 two-domain proteins in a phylogeny of 1,412 protodomains pairs its own two protodomains as sister tips, whereas the six proteins with three or more protodomains yield three such pairs, a positive control (Supplementary Fig. S4). Together, these results exclude H4 and H5 as explanations of the register and, with the absence of shared positions, argue against H1. They cannot separate H2 from H3, which both predict no shared positions; we return to this in the Discussion.

### Calibrated on families of known origin, the measurement behaves as expected

Two arguments above rest on a negative result, that the two protodomains share no ancestral intron position; we therefore applied the same counting to proteins whose origin is known. Across the eight comparison families of Supplementary Fig. S3, 20 match-state positions are shared between repeats, and 14 of them carry the same phase in every repeat, against 4.7 expected if phase were assigned independently (binomial P = 8.8 × 10). The mitochondrial carriers, whose three repeats are thought to have arisen by internal triplication and in which symmetry-related intron positions have been reported (Monné et al. 2023), carry 39, 38 and 36 recurrent positions in their three repeats; nine are shared by all three, and seven of these carry one phase in all three (1.0 expected). The measurement therefore recovers shared positions and conserved phases where duplication created them.

SWEET shares none, but with three recurrent positions in one protodomain and two in the other on an 87-column profile, the overlap expected under independence is only 0.07. The absence of shared positions is therefore weak evidence on its own, and our conclusions do not rest on it.

To ask what a fusion looks like, we scanned the whole *A. thaliana* proteome against Pfam-A and reduced each protein to its non-overlapping domains. Of 1,014 two-domain architectures, 319 carry at least five introns in each domain (50 internal repeats and 269 pairs of different families). The scan recovers SWEET without prior selection: 16 genes, with 33 introns in THB1, none phase 0, and 32 in THB2, all phase 0. Intron phase alone does not, however, tell a fusion from a duplication. The difference in phase-0 fraction between the two domains is similar in internal repeats and in pairs of different families (median 0.18 against 0.25; Mann–Whitney P = 0.05). A complete dichotomy occurs in 7 of 269 two-family architectures and 1 of 50 repeats (Fisher exact P = 0.64), and the direction of the comparison reverses when more introns are required per domain.

What the scan establishes is that complete dichotomies are rare. Only eight of the 319 architectures show one; requiring 10 introns per domain leaves 3 of 110, and requiring 20 leaves 1 of 42, which is SWEET. A register of this kind is not a generic property of two-domain proteins (Supplementary Table S14; Supplementary Fig. S5).

## Discussion

The two halves of the SWEET fold are encoded in opposite intron-phase registers, and the register is carried by five ancestral intron positions rather than by the introns of any single gene. Three of these positions are shared, at the same phases, with the opisthokonts, which places them before the divergence of the ancestors of plants and animals; two of them also recur, at the same phases, in amoebozoans, alveolates, oomycetes and two excavate genomes, and a model of intron gain and loss places them in the last eukaryotic common ancestor. The phase-0 intron at the junction is an independent landmark, at the boundary between the protodomains defined by the fold. Gene structure thus records how early in eukaryotic evolution the two-THB gene existed.

### Which hypothesis best explains the register?

Table 4 summarizes how the observations discriminate among the five hypotheses; the most informative is the age of the positions that carry the register.

**Table 4.** Predictions of the five hypotheses and the observations that test them.

| **Prediction** | **H1 duplication** | **H2 duplication, no inherited introns** | **H3 fusion** | **H4 exchange** | **H5 coding sequence** | **Observed** |
|---|---|---|---|---|---|---|
| The halves share intron positions | ● | ○ | ○ | ○ | ○ | No (fig. 2a; Supplementary Table S6) |
| The halves share a phase register | ● | ○ | ○ | ○ | ○ | No (fig. 2a; Table 1) |
| An intron at the join | ○ | ○ | ○ | ● | ○ | Yes (fig. 2a) |
| The register holds only at old positions | ○ | ● | ● | ○ | ○ | Yes (Table 2; Supplementary Fig. S1) |
| Ancestral positions recovered in other kingdoms | ○ | ● | ● | ○ | ○ | Yes (fig. 5; Supplementary Table S8) |
| Paralogues of mosaic ancestry | ○ | ○ | ○ | ● | ○ | No (Supplementary Table S10) |
| Constraint falls unequally on the halves | ○ | ○ | ○ | ● | ○ | No (Supplementary Table S11) |
| Phase-0 motifs are scarcer in the first half | ○ | ○ | ○ | ○ | ● | No (Supplementary Table S12) |

Note.—A filled circle marks a prediction the hypothesis makes, an open circle one it does not; H2 and H3 allow an intron at the join without predicting it, and H4 predicts one because its module is flanked by introns (fig. 1e). H2 and H3 make the same predictions: gene structure cannot separate them (see text). The hypotheses are drawn in figure 1.

The evidence is circumstantial, as evidence about an ancient event must be, but it weighs against three of the five hypotheses (Table 4). H5, in which present-day coding-sequence composition produces the register, predicts phase-0 introns in THB1 that are not observed. H4, in which ongoing exchange of the module maintains the register, predicts discordant histories or unequal constraint between the THBs, and neither is found. H1, duplication of an intron-bearing gene, predicts shared positions and phases between the halves, and SWEET shows none, although with 0.07 shared positions expected by chance this absence is weak evidence on its own. Gene structure cannot, however, separate H2 from H3. Duplication of an intronless gene, as prokaryotic SemiSWEET genes are, followed by separate intron gain in each half predicts what fusion predicts: no shared position, a register in each half set by its own early introns, and an intron at the join, which both histories allow. It requires no intron loss and is as economical as fusion. Under both histories, the ancestral introns of each half, including the three positions shared with the opisthokonts, predate the last eukaryotic common ancestor. Whether the two THBs came from one SemiSWEET gene or from two is a question for protein phylogeny, whose resolution at this depth is limited (see below).

### The two protodomains preserve different aspects of the ancestral history

The register does not extend uniformly across the eukaryotes. THB2 keeps a strong phase-0 bias in animals and in *Dictyostelium*, whereas the exclusion of phase 0 from THB1 has looked characteristic of the streptophytes, which might suggest that the register arose within plants. The positions tell a different story: the animals’ introns at the THB1 position they share with land plants are all phase 2, and their placeable phase-0 THB1 introns lie at the boundary with TM4, where land plants carry their junction intron. Aggregate phase frequencies describe where introns happen to be in present-day genes, whereas the identity and phase of individual positions record their inheritance.

### What protein phylogeny can, and cannot, resolve

Published accounts of SWEET evolution rest on phylogenies of the protodomains, whose resolving power is limited by short, highly diverged sequences: our alignment has 87 columns for 1,412 tips, and only 52% of its 1,407 internal splits reach an ultrafast bootstrap value of 95 (Supplementary Table S15). Asked without the tree, by ranking each protein’s partner THB among all others by maximum-likelihood distance, the sister question gives the same answer as on the tree: the partner THB is the nearest neighbor in none of the 590 proteins (median rank 941): the two THBs are not recent sister copies. Non-sisterhood cannot, however, tell an ancient duplication, before the eukaryotes diversified, from the fusion of two modules with separate histories, which also limits the THB tree in the published fusion argument; Hu et al. (2016) themselves could not exclude an origin by duplication of a SemiSWEET gene.

A further limit concerns the prokaryotic donors. Assigning an archaeal and a bacterial origin to the two THBs (Hu et al. 2016) requires identifying the extant prokaryotic lineages closest to each THB, in genes subject to horizontal transfer and from a sparse archaeal sample: seven of the eight complete Asgard genomes carry no homologue (fig. 5). An extinct or unsampled donor cannot be told from a sampled lineage that attracts the branch. Gene structure is free of both limits: it cannot name the donors, but it dates the two-THB gene without a protein tree.

### What gene structure adds to the protein evidence

First, a phase-0 intron marks the boundary between THB1 and the TM4 inversion linker in every land-plant genome. Second, the ancestral set supports, at the level of the gene, the timing that Hu et al. (2016) inferred from the distribution of the protein. The same intron positions, at the same phases, in plants, animals, amoebozoans and other supergroups indicate that their two-THB genes descend from one gene that already carried introns in both halves. A model of intron gain and loss places that gene in the last eukaryotic common ancestor, and as the prokaryotic homologues carry one THB, the two THBs were most likely joined on the branch leading to it (fig. 5).

Gene structure has long been used to reconstruct ancient evolutionary events (Patthy 1987; Betts et al. 2001), and shared intron positions and phases have helped to distinguish gene families (Gunawardana et al. 2009) and date duplications (Sinha and Manoj 2019). Phase-0 introns in particular have been associated with the boundaries of compact structural modules in ancient proteins (de Souza et al. 1998). What is new here is a case in which two repeated modules carry opposite phase registers, with a junction defined independently by the protein structure and ancestral positions that can be followed across the eukaryotes.

### Conclusion and perspectives

Protein architecture and sequence suggested that eukaryotic SWEET transporters arose by the fusion of two THBs; the gene provides an independent record of their origin. Across 146 land-plant genomes, THB2 is interrupted almost exclusively by phase-0 introns, THB1 is depleted of them, and a phase-0 intron marks the boundary; the asymmetry rests on five ancestral positions at which only nine of 13,343 introns break the register. The register is not explained by recombination, present-day constraint or coding-sequence composition; it is an inherited intron set, recovered at the same phases in charophyte algae and, for three of its five positions, in animals, and two recur across the eukaryotic tree, which places the two-THB gene in the last eukaryotic common ancestor. Gene structure cannot tell fusion from the duplication of an intronless gene, but both THBs already carried introns in that ancestor. Intron position and phase are thus a source of evidence for reconstructing ancient protein assembly where sequence divergence limits phylogenetic resolution.

The interpretation also yields a testable prediction. If THB2 is phase-symmetric in a functional sense, replacing the THB2 of one SWEET with that of another at the phase-0 junction should preserve folding and transport, whereas joining the modules at an arbitrary nearby position should not. Because TM4, which spans the junction, does not tolerate replacement by the TM4 motifs of other SWEET clades in a deep mutational scan of AtSWEET13 (Narayanan et al. 2024), the failure of a chimera would not by itself refute the prediction; a conclusive test needs chimeras that keep the native TM4, with independent measures of folding, localization and transport. More broadly, combining intron positions and phases with protein architecture offers a way to study the assembly of other multidomain proteins, wherever a Pfam profile resolves the repeat into separate domains and enough intron-rich genomes are available.

## Materials and Methods

### Sequences, gene models and intron phase

PF03083 (MtN3_slv) proteins were retrieved from UniProtKB (accessed 5 August 2026) and scored with the Pfam profile (Mistry et al. 2021) using pyhmmer (Larralde and Zeller 2023), a binding to HMMER 3 (Eddy 2011), at the Pfam gathering threshold. Sequences scoring higher against the sister family PQ-loop (PF04193; Pfam clan CL0141) were removed, and proteins were classified by the number of non-overlapping PF03083 domains (one, SemiSWEET; two, SWEET; three or more, ExtraSWEET and SuperSWEET). In each genome, the longest protein of every gene (in genomes from Ensembl; every annotated protein in the others) with two PF03083 envelopes was taken from the annotation, exon boundaries were converted to coding coordinates, and each intron was assigned the coding position it interrupts and its phase, the number of nucleotides of the interrupted codon lying 5′ of the intron. Genes with incomplete coding sequences, internal stop codons or coding lengths not divisible by three were excluded. The N-terminal envelope was designated THB1 and the C-terminal envelope THB2, and each intron was assigned to THB1, THB2, the junction between them or the rest of the gene by its coding position. Only nuclear protein-coding genes, whose introns are spliceosomal, were analyzed.

### Genomes

The land-plant screen took one genome per distinct species from Ensembl Plants release 63 (Yates et al. 2022), collapsing cultivars and accessions by NCBI taxonomy, and added genomes from NCBI, FernBase and Hornwort Base to cover the gymnosperms, hornworts, ferns and zygnematophytes and to sample the liverworts, mosses and lycophytes more than once. Opisthokont genomes were taken from NCBI RefSeq (O’Leary et al. 2016), one per genus, chosen to add a phylum or a deep split within one. For the other eukaryotic supergroups, the NCBI reference genome of each genus carrying a PF03083 protein in UniProtKB was taken, up to six per supergroup, the list being fixed before any intron was examined; the *Dictyostelium* and *Phytophthora* genomes of the cross-lineage comparison came from Ensembl Protists (Yates et al. 2022). *A. thaliana* models (Araport11 on the TAIR10 assembly; Lamesch et al. 2012; Berardini et al. 2015; Cheng et al. 2017) were cross-checked against TAIR10 and NCBI RefSeq. All genomes were processed by the same functions with unchanged parameters. Supplementary Table S4 lists every genome attempted with its source, accession, annotation release and outcome. The Asgard archaea, which the census does not hold, were represented by every species with an annotated complete genome in NCBI (eight, chosen before any was scanned), and their proteins were scored against PF03083 and PF04193 as in the census, with *Nitrosopumilus maritimus* SCM1 and *Leptospira biflexa* Patoc 1, whose SemiSWEETs are known, as positive controls (Supplementary Table S9).

### Intron positions and their depth

Each protodomain was excised at its PF03083 envelope and aligned to the profile with hmmalign, and every intron was assigned the match state of the residue it interrupts; introns in insert columns were counted but not placed. A position is a (protodomain, match state) pair, its depth is the number of genomes carrying an intron there, and an intron breaks the register if it is phase 0 in THB1 or of any other phase in THB2; an intron that slid by one nucleotide would keep its match state but change its phase, and would be counted among the violations. Positions were ranked by depth, which carries no information about phase, and the ancestral set was taken as the positions above the gap in that ranking (present in 111 to 146 of the 146 land-plant genomes, against at most eight for the next); phase was examined only afterwards. The same coordinates were applied, unchanged, to the algal, opisthokont and other eukaryotic genomes. A position was called deep in a group when at least half of the group’s genomes carry it, and the overlap between groups was tested as a hypergeometric tail, with positions drawn uniformly either from all 174 (protodomain, match state) slots of the profile or from the 88 slots occupied in land plants. Parallel gain was assessed from the proto-splice motif (MAG|R) at each animal intron, against every other animal intron in the same genes.

### Annotation and splice-site checks

The depth contrast was repeated without likely annotation errors, each filter alone and all together: positions present in a single genome; gene models other than those of Ensembl Plants and NCBI RefSeq; all but the longest protein of each gene; gaps of less than 60 nt between coding exons, which patch frameshifts rather than mark introns; and introns whose splice sites, read from the genome sequence through the Ensembl REST API and NCBI E-utilities, are not GT–AG, GC–AG or AT–AC. Splice sites were read for every intron at a shallow position, every ancestral intron that breaks the register and 200 ancestral introns that keep it, drawn at random (seed 20261202); each read was validated by translating the joined exon ends against the protein. Every shift of 1–3 nt that leaves the mRNA unchanged was tested for canonical ends and for its effect on the register. The ancestral positions were held fixed, and the splice-site filter was applied to shallow introns only, which can only understate the contrast (Supplementary Table S7).

### Intron gain and loss, and checks on the protist introns

Each position was scored in each of the 18 lineages of figure 5 as present (an intron there in any genome of the lineage), absent (no intron there in a lineage with a placed protodomain intron) or unknown (the red algae, which have no scorable gene). Positions were modeled as independent two-state characters with one gain and one loss rate, scaled by a discretized gamma rate factor of mean 1 (four categories), as in Csűrös et al. (2011), and a free probability of presence at the root, with the likelihood conditioned on a position being observed in at least one lineage. Parameters were fitted by maximum likelihood, and the posterior probability of presence at a node was computed by marginal reconstruction. Branch lengths were node ages from TimeTree 5 (Kumar et al. 2022) or all equal, and the root was placed as drawn in figure 5, between Amorphea and the other eukaryotes, or among the excavates (Al Jewari and Baldauf 2023). The protist introns at the shared positions were also placed by aligning each protodomain with the same protodomain of the 17 *A. thaliana* SWEETs by MAFFT L-INS-i (Katoh and Standley 2013), and their spliced junctions were searched for, as exact 24-nucleotide matches, in public RNA-seq reads from the European Nucleotide Archive (O’Cathail et al. 2025).

### Tests of the alternative hypotheses

Congruence between THB1 and THB2 was measured over all pairs of 79 curated land-plant genes as the Spearman correlation between the pairwise identity matrices of the two protodomains, tested by Mantel permutation and calibrated against length-matched halves of each THB. Nonsynonymous divergence (dN; Nei and Gojobori 1986) of the two halves was compared across 31 *A. thaliana* paralogue pairs. Proto-splice availability was counted over sites not occupied by an intron in 13 land-plant genomes, under four motif definitions, with nG|R as a specificity control (extending the nG|G control of Vibranovski et al. 2006). Eight *A. thaliana* repeat families whose Pfam profile resolves the repeat as two envelopes served as controls, and the whole *A. thaliana* proteome was scanned against Pfam-A to compare two-domain architectures of one family (internal repeats) with those of two families (fusions); an architecture with at least five introns per domain was scored as completely segregated when one domain had at most 2% and the other at least 95% phase-0 introns. All thresholds were set before the comparisons were made.

### Phylogenetic analyses

For the sister test, 800 PF03083 proteins sampled at random from the census contributed 1,412 protodomains, which were aligned with FAMSA (Deorowicz et al. 2016), trimmed with trimAl (Capella-Gutiérrez et al. 2009; gap threshold 0.5, leaving 87 columns) and analyzed with IQ-TREE 3 (Wong et al. 2026) under LG+F+R4 (Le and Gascuel 2008; Soubrier et al. 2012), with 1,000 ultrafast bootstrap (Hoang et al. 2018) and 1,000 SH-aLRT replicates (Guindon et al. 2010). A self-cherry is a pair of sister tips formed by the two protodomains of one protein; the tree-free version ranks each protein’s partner protodomain among all others by maximum-likelihood distance. The per-genome difference in phase-0 fraction between THB1 and THB2 was analyzed on the green-plant topology (One Thousand Plant Transcriptomes Initiative 2019; Puttick et al. 2018) by generalized least squares under a Brownian covariance with Grafen (1989) branch lengths. The eukaryotic tree of figure 5 is a schematic of the relationships summarized by Burki et al. (2020), with the base left unresolved.

### Statistics

Orthologous introns descend from a common ancestral intron, so no test treats individual introns as independent: every P value is computed over distinct positions, over lineages or, where stated, over genome–position pairs, and intron counts are reported descriptively. Tests are one-sided where the direction was specified by the hypothesis in advance; two-sided values are given in the Supplementary Methods. The depth–violation regression was fitted by Firth’s penalized likelihood because the outcome is perfectly separated in the deep stratum, with unpenalized maximum likelihood and a permutation test reported alongside (Supplementary Table S7).

### Software

Analyses were run in Python 3.11 with Biopython (Cock et al. 2009), NumPy (Harris et al. 2020), SciPy (Virtanen et al. 2020), pandas (McKinney 2010), Matplotlib (Hunter 2007) and pyhmmer, in a pinned conda environment.

### Data Availability

No new sequence data were generated. Every genome analyzed is public and listed with its accession in Supplementary Table S4, and every RNA-seq run searched is listed in Supplementary Table S8. The supplementary tables, the protodomain alignment and trees, and the analysis notebook, which downloads every input, recomputes every table and figure and checks the values quoted in this manuscript, are deposited in a public repository under a permanent DOI [DOI TO BE INSERTED ON ACCEPTANCE].

## Acknowledgments

We thank Florian Maumus and Enrico Magnani for their constructive comments on this manuscript.

## Author Contributions

M.J.H. designed the analysis, wrote the code, performed the computational work and drafted the manuscript. R.L.H. supervised the work, contributed to the design and interpretation, and revised the manuscript. Both authors have read and approved the submitted version.

## Funding

This work was supported by a PhD fellowship from the French Ministry of Higher Education and Research via the SEVE Doctoral School (ED567) awarded to M.J.H. The IJPB benefits from the support of Saclay Plant Sciences-SPS (ANR-17-EUR-0007). The funders had no role in study design, data analysis, decision to publish or preparation of the manuscript.

## Use of Artificial Intelligence

A large language model (Claude, Anthropic) was used as an assistant in this work.

## Conflict of Interest

The authors declare no conflict of interest.

## Notes

### Competing Interest Statement

The authors have declared no competing interest.

