## Supplementary figures and method for "An ancestral intron set records the origin of SWEET transporters"

Supplementary Methods, five supplementary figures (S1–S5) and fifteen supplementary tables (S1–S15). The tables are deposited as tab-separated files; each holds every block of one question, and each block starts with a line beginning "# Block" followed by its own header row.

**Supplementary Methods**

***Census and family assignment***

The UniProtKB census is a live query whose totals grow with the database; the counts reported are a snapshot taken on 5 August 2026. Candidate sequences were scored against the PF03083 profile at the Pfam gathering threshold (GA = 23.7) rather than an arbitrary E-value, and the number of non-overlapping domain hits per sequence was counted. Because PF03083 belongs to Pfam clan CL0141 with PF04193 (PQ-loop), every sequence was also scored against PF04193 and assigned to whichever family gave the higher bit score. Sequences were partitioned into 13 lineage groups by the NCBI taxonomic lineage supplied by UniProt (Supplementary Table S9). The census holds no protein of the Asgard archaea, the archaea closest to the eukaryotes (Eme et al. 2023), which were therefore screened directly, in every species with an annotated complete genome in NCBI (eight species, one assembly each, listed on 21 October 2026 before any was scanned; complete genomes, so that an absence is not an artifact of an incomplete metagenome-assembled genome). NCBI Taxonomy places two of them, *Candidatus* Flexarchaeum multiprotrusionis and *Candidatus* Margulisarchaeum peptidophila, in the Hodarchaeales, which Eme et al. (2023) place as the sister group of the eukaryotes. Every protein was scored against PF03083 and PF04193 at the gathering thresholds and assigned to the family with the higher bit score, as in the census. Both positive controls recover their known SemiSWEET, as an NCBI protein identical in sequence to the UniProtKB entry: *Nitrosopumilus maritimus* SCM1 (WP_012215332.1, identical to A9A2D4, a PF03083 protein of the census; 36.6 bits) and *Leptospira biflexa* Patoc 1 (WP_012388598.1, identical to B0SR19), one of the two SemiSWEETs whose structures Xu et al. (2014) solved, which scores slightly higher against PQ-loop (41.5 against 40.7 bits). The PF03083 census therefore does not hold every prokaryotic SemiSWEET. Of the Asgard genomes, only *Candidatus* Lokiarchaeum ossiferum encodes a homologue, WP_457916903.1 (94 residues, one THB), which likewise scores higher against PQ-loop (50.9 against 33.4 bits); no Asgard genome encodes a protein with two domains of either family (Supplementary Table S9).

***Gene models and intron classes***

Introns were read only from annotations of nuclear protein-coding genes, whose introns are spliceosomal. Self-splicing group I and group II introns occur in organellar and bacterial genomes, and group I introns also in nuclear rRNA genes of protists and fungi (Roy and Gilbert 2006); plastid, mitochondrial and rRNA genes were not analyzed, so no step separating the intron classes was needed. Junction introns are extra-protodomain introns lying 3′ of the THB1 envelope and 5′ of the THB2 envelope.

***The land-plant screen***

The species list was taken from the Ensembl Plants release 63 manifest (267 entries). Entries were collapsed to distinct binomials by the NCBI taxonomic lineage of each taxonomy identifier, because 145 of the 267 are cultivars or accessions of 13 species and entering them separately would count one genome up to 48 times; one representative entry was kept per binomial, leaving 125 species. Ensembl Plants carries no gymnosperm, hornwort, fern or zygnematophyte and samples the liverworts, mosses and lycophytes once each, so 18 further genomes were taken from three other resources and processed by the same envelope, coding-length and phase rules, keyed on the annotation attribute that links protein to coding sequence in each source: from NCBI, the conifers *Cryptomeria japonica* (GCF_030272615.1), *Taxus chinensis* (GCA_019776745.2) and *Pinus longaeva* (GCA_056508025.1), the zygnematophyte *Closterium* sp. NIES-65 (GCA_948144175.1), the lycophyte *Diphasiastrum complanatum*, the mosses *Sphagnum fallax*, *S. magellanicum* and *Ceratodon purpureus*, the liverworts *Riccia fluitans* and *Marchantia paleacea* and the ferns *Adiantum nelumboides* and *Azolla caroliniana*; from Hornwort Base, *Anthoceros agrestis* (Bonn strain) and *A. punctatus*; and from FernBase, *Adiantum capillus-veneris*, *Ceratopteris richardii*, *Azolla filiculoides* and *Salvinia cucullata*. Of 160 genomes screened, 156 could be scored; the four that could not are three red algae and *Ostreococcus lucimarinus*, none of which carries a two-envelope PF03083 gene with an intron in a usable coding sequence.

***Opisthokont and other eukaryotic genomes***

Animal genomes were taken from NCBI RefSeq for every animal phylum in which a two-envelope PF03083 gene could be found, one genome per genus, the NCBI reference genome where one is designated, chosen to add a phylum or a deep split within one rather than a second sample of a phylum already present. Choanoflagellates, the filasterean *Capsaspora owczarzaki*, the ichthyosporean *Sphaeroforma arctica* and nine fungi were screened by the same rules; four animal genomes and eight fungi carry no two-envelope PF03083 gene with an intron in a usable coding sequence. Annotation provenance was read from the header of each GFF3 file rather than from the NCBI Datasets record, which omits it for some current assemblies, and taxa were matched on NCBI taxonomy identifiers because names are revised (*Ustilago maydis* is now *Mycosarcoma maydis*). For the other eukaryotic supergroups, 42 genomes in 10 supergroups were attempted: for each genus carrying a PF03083 protein in UniProtKB, the NCBI reference genome with an annotation, up to six per supergroup, with three annotated genomes lacking any PF03083 protein added as absence tests and the *Dictyostelium* and *Phytophthora* genomes of the cross-lineage comparison re-scored from NCBI; the list was fixed before any intron was examined. 17 genomes carry a two-THB SWEET gene with introns in both protodomains; 8 carry introns in at most one protodomain and are reported but kept out of the tests, and 17 carry no scorable gene. *Phytophthora infestans* and *P. sojae* are also kept out of the pooled tests, so that one genus is not counted three times.

***Positions, depth and the order of analysis***

Positions were expressed in PF03083 match-state coordinates rather than as offsets from the start of an envelope because an upstream insertion or deletion shifts every downstream offset: in offset coordinates the 302 protodomain introns of the curated land-plant set resolve into 17 apparent positions (ten in THB1, seven in THB2), in match-state coordinates into five (Supplementary Table S6). Each protodomain of each scored gene was aligned to the profile with hmmalign, one batch per protodomain per genome. Reading depth as age assumes that a position shared by distant genomes was inherited rather than gained in parallel; parallel gain is a small minority of the positions shared by distant eukaryotes (Sverdlov et al. 2005) and cannot account for a position present at one phase in every one of 146 genomes. The order of analysis matters because the ancestral set is used immediately afterwards to test a prediction about phase: introns were placed on positions, a coordinate that carries no phase; positions were ranked by depth, which carries none either; and only the positions above the gap were then examined for phase. A position is a column, not a column and a phase together, so an intron of unexpected phase stays at its position instead of becoming a position of its own. Position-level probabilities were computed as the product over distinct positions of the genome-wide probability of the observed phase class (0.568 for phase 0 in *A. thaliana*); the five match-state positions give 0.026, and the 17 apparent offset positions would give 4.3 × 10⁻⁶, a difference produced by the coordinate system rather than by the data.

Outside the land plants, positions were placed by the same functions but kept out of the land-plant position table, because a non-land-plant genome inside it would sit on both sides of the depth comparison. For parallel gain, coding sequence was fetched for each animal assembly from the NCBI cds_from_genomic file, keyed on the protein identifier, and the motif at each intron was recorded under the MAG|R and AG|G definitions, with nG|R as a specificity control (extending the nG|G control of Vibranovski et al. 2006). The contrast is every animal intron that does not sit at a land-plant ancestral position, a rule rather than a choice of comparison positions, and per-position rates are reported beside the pooled one (Supplementary Table S8).

***The age of the positions, and checks on the protist introns***

Model of intron gain and loss. The tips are the 18 lineages of figure 5, with the genomes of the figure; the 122 characters are every position observed in at least one of them. Each character evolves as a continuous-time Markov chain with gain rate λ and loss rate μ, both multiplied by the rate of one of four equiprobable categories of a gamma distribution of mean 1 and shape α, each category represented by its mean; the probability of presence at the root is a free parameter. The pattern absent in every scored lineage cannot be observed, so the likelihood of each character is divided by one minus the probability of that pattern. The four parameters were fitted by bounded L-BFGS-B from six starting points (λ from 10⁻⁴ to 50 and μ from 10⁻⁴ to 500 per unit branch length, α from 0.1 to 50, root probability from 10⁻⁴ to 0.9999), and posteriors at internal nodes were computed by an inside–outside pass and averaged over the categories by their posterior weights. TimeTree branch lengths were built from pairwise divergence times between one representative species per lineage (two for the charophytes), retrieved from the TimeTree 5 API: the adjusted time, which TimeTree computes so that no node is older than its parent (Kumar et al. 2022), or the median when no adjusted time is given. Each node takes the oldest divergence among pairs of representatives drawn from different children and is kept at least 10 million years older than its oldest child; branches are in billions of years. Branch lengths from Grafen's (1989) node heights, tried first, gave no fit with finite rates and were not used. The three roots are the polytomy of figure 5 (Amorphea, Diaphoretickes, Discoba and Metamonada), a split between Amorphea and the rest, and an excavate root with Metamonada branching first and Discoba next (after Al Jewari and Baldauf 2023, with Metamonada kept as one tip).

Under each root, the model with TimeTree branch lengths and rate variation fits best (AIC 1362.66 under the root drawn in figure 5). Rate variation improves the fit by 10 to 19 AIC units at either branch-length setting, and TimeTree branch lengths improve it by 1.6 to 5.3 units over equal lengths. Without rate variation, THB1 match state 19 and THB2 match state 23 keep posteriors at LECA of at least 0.99 and 0.97 with TimeTree branch lengths, and THB2 match state 63 has 0.75–0.80. With equal branch lengths and no rate variation, the fit drives the root probability to its lower bound under two of the three roots, where no position exceeds 0.01 at LECA; under the root drawn in figure 5, the two positions have 0.85 and 0.24. Under the excavate root, the posterior at the common ancestor of Amorphea and Diaphoretickes is at least 0.99 for both positions. Restricted to the genomes with introns in both protodomains, as in the overlap tests, the best-fitting model gives both positions at least 0.99 at LECA and THB2 match state 63 0.62–0.63. For the simulation check, 2,000 characters were simulated under the fitted parameters on each tree, those observed in at least one scored lineage were kept (1,300 to 1,322) and refitted, and the posterior at the root was compared with the simulated state: every character with a posterior above 0.9 (31 to 41 per tree) was present at the root, against 7% of those below 0.1. The rates themselves are weakly identified (the refitted rates differ from the simulated ones by up to fivefold), so only the posteriors are interpreted (Supplementary Table S8).

Alignment and transcript checks. Every protist intron at THB1 match state 19 or THB2 match states 23 and 63 was re-placed by the survey's own functions, which reproduce its residue and phase, and its protodomain was aligned with the same protodomain of the 17 *A. thaliana* SWEETs (TAIR10 envelopes) by MAFFT 7 with --localpair --maxiterate 1000. In *A. thaliana*, the introns at these positions are the first phase-2 intron of THB1 and the first and second phase-0 introns of THB2, 16 genes each; at each position all 16 fall in one alignment column, and a protist intron agrees if it falls in that column. For transcript support, the coding sequence of each protein was fetched from NCBI and had to translate into the protein scored (under the ciliate code for *Blepharisma stoltei*). Three 24-mers span each spliced junction (16 + 8, 12 + 12 and 8 + 16 nucleotides), and a 24-mer at the middle of the gene's longest exon is its expression control; these and their reverse complements were searched for exactly in Illumina RNA-seq runs of the species in the European Nucleotide Archive with at least one million reads, up to three per species, from distinct studies where possible and largest first. The first four million reads of the first file of each run were streamed and searched, and none was stored. A junction is supported by at least two distinct reads; identical reads, which may be PCR duplicates, are counted once. By a rule fixed before it was applied, species in which no gene reached two reads at either a junction or a control were searched again over the first 40 million reads of each run. A gene with no read at either is not expressed in the runs searched, which is evidence neither for nor against its model.

***Annotation checks***

Phases recomputed directly from the Ensembl Plants TAIR10 GFF3 agree for 17 of 17 *A. thaliana* genes, and the same comparison for rice against IRGSP-1.0 agrees for 6 of 6; NCBI RefSeq (GCF_000001735.4, TAIR10.1) gives an identical phase series for 17 of 17 genes. These sources share the TAIR10 assembly and much of its annotation, so the agreement is a consistency check. Intron coordinates also agree with PlantIntronDB (Wang et al. 2023) for all 13 AtSWEET introns it lists; because PlantIntronDB takes intron coordinates from the reference annotation and selects introns by intronic RNA-seq coverage, this agreement is likewise a consistency check rather than independent evidence for the splice sites. All annotated isoforms were enumerated: four genes carry two or three isoforms, and of the 11 alternative isoforms exactly one departs from the register, AT5G40260.2, whose alternative splice site places its final intron at phase 1 within THB2 (Supplementary Table S2).

Splice sites were read for 374 of the 382 introns sampled (Methods), and every read passed the reading-frame check. Non-canonical ends are commoner at the shallow positions (20 of 169 introns) than in the random ancestral sample (0 of 196), and six of the nine ancestral introns that break the register are non-canonical. One shallow position, THB1 match state 9, is shared by three fern genomes whose introns there read CT…AC, a GT…AG intron annotated on the wrong strand, which shows that an annotation error can recur across genomes annotated by one pipeline. A repeat at the exon–intron boundary, which would let an intron slide by 1–3 nt without changing the mRNA, is common (150 of the 196 ancestral introns), but in none of the 348 canonical introns does such a slide keep canonical ends, and in no intron does a slide to canonical ends remove a violation: the phase of a canonical intron is fixed by the genome sequence. Two shallow introns lie within 2 nt of an ancestral intron, and both are non-canonical. The deepest shallow position that breaks the register, THB1 match state 57, carries nine phase-0 introns in eight genomes, all with GT–AG ends and 180–632 nt long, as expected of an intron gained after the register was set (Supplementary Table S7).

Variants within the junction introns of the *A. thaliana* SWEET genes were extracted from the 1001 Genomes variant set (1001 Genomes Consortium 2016). Splice sites were defined as the two intronic nucleotides at each end of an intron, and depletion was tested against the null that each variant falls uniformly within its intron, so that a variant in an intron of length L hits a splice site with probability 4/L. The 14 junction introns span 2,176 bp and carry 220 segregating variants, none at a splice site against 5.45 expected (exact P = 3.9 × 10⁻³; Supplementary Table S3). Splice sites are constrained in introns generally, so the result shows that these splice sites are functional, not that the junction intron is under special selection.

***Tests of the alternative hypotheses***

PF03083 envelopes were excised from each of the 79 curated land-plant proteins and all 3,081 pairwise identities computed separately for THB1 and THB2 by global Needleman–Wunsch alignment (BLOSUM62, gap open −11, extend −1). Congruence was measured by Spearman correlation and tested by a Mantel permutation (2,000 permutations, seed 42); P = 5.0 × 10⁻⁴ is the floor of that permutation count. For length-matched calibration, each THB was cut into two contiguous pieces of about 45 residues; pieces of different THBs were correlated with each other, and the two pieces of one THB with each other (between THBs ρ = 0.42 and 0.51; within a THB ρ = 0.55 and 0.57; Supplementary Table S10). Departure of individual pairs was measured as the standardized difference between their THB1 and THB2 identities, with thresholds of three and four standard deviations set in advance. Codon alignments of *A. thaliana* paralogue pairs were obtained by back-translating protein alignments, and dN and dS were estimated by the Nei–Gojobori method; because dS is saturated in 27 of the 31 pairs, the comparison of the two halves uses dN and is repeated on the raw nonsynonymous proportion pN.

Proto-splice availability was counted on the 13 land-plant genomes for which coding sequence rather than protein was retrieved. The measurement was calibrated before it was applied: across every canonical *A. thaliana* coding sequence, introns are 56.4% phase 0 while proto-splice availability predicts 38.4%, reproducing the published rejection of the model. The four motif definitions do not agree even on the sign of the predicted difference between the protodomains (MAG|R −0.118, AG|G +0.146, nAG|n +0.076, nG|R control +0.013). The apparent AG|G signal at match state 7 is a conserved glycine codon preceded by a codon ending in A, the amino-acid artifact Long and Rosenberg (2000) describe.

The control families were chosen before their phases were examined, by a rule about what the method can measure: of 28 candidate repeat families screened in the *A. thaliana* proteome, the eight retained are every family besides SWEET whose Pfam profile resolves the repeat as two separate envelopes in at least a dozen proteins. The families excluded, among them aquaporins, MFS_1, AA_permease, TPT, Nramp, Zip, Na_H_Exchanger, Mem_trans, Bax1-I and Mpv17_PMP22, give a single envelope and cannot be scored by this method in either direction. Positions were required to recur in at least two species, because a position seen once cannot be told from a gene-model error; the same filter applied to SWEET reproduces the five ancestral positions. For the duplication calibration, agreement expected by chance is one in three for two repeats and one in nine for three, and the overlap expected under independent placement is reported for each family (Supplementary Table S14). For the architecture scan, every representative *A. thaliana* protein was scanned against Pfam-A at each family's gathering threshold and reduced to an architecture by keeping domains in order of bit score unless they overlap a domain already kept.

***Phylogenetic analyses***

The sister test was computed on a tree of 800 proteins drawn at random (seed 42) from the census. They contributed 1,412 protodomains: 591 proteins with exactly two, six with three or more, and the rest single-domain SemiSWEETs. Sampling is done at the level of the protein, so both protodomains of a sampled protein always enter together and a self-cherry cannot be excluded by the sampling itself. Protodomains of fewer than 40 residues were skipped. Sequences were aligned with FAMSA 2.4.1, trimmed with trimAl 1.5.1 at a gap threshold of 0.5 (leaving 87 columns), and analyzed with IQ-TREE 3.1.1 under LG+F+R4, specified directly rather than chosen by a model-selection step, with 1,000 ultrafast bootstrap and 1,000 SH-aLRT replicates. Alignment length, parsimony-informative columns and total tree length are read from the IQ-TREE report; branch support is read from the tree file (Supplementary Table S15). The tree-free version uses the maximum-likelihood distance matrix of the same run.

For the phylogenetic regression, Grafen branch lengths set a length from node depth alone because the topology is a cladogram. The test uses 42 of the 43 green-plant taxa: *Auxenochlorella protothecoides* carries no THB2 intron and yields no paired difference. Genome-wide phase distributions were computed from the Ensembl Plants TAIR10 (release 63) and IRGSP-1.0 annotations: 237,739 introns in 21,331 *A. thaliana* genes (phase 0, 0.568; phase 1, 0.215; phase 2, 0.217) and 123,293 introns in 22,386 rice genes (0.555, 0.225, 0.220). For the background null, one transcript per gene was kept (most CDS blocks, ties broken by length), genes were filtered to a coding length of 600–900 nt and four to six introns, each gene's introns were assigned to the first or second half of its coding sequence by fractional position, and a gene was scored as showing the dichotomy if no first-half intron was phase 0 and every second-half intron was (Supplementary Table S7). For the eukaryote-wide survey, the overlap between each group's positions and the land-plant and opisthokont deep positions was tested as for the opisthokonts, per supergroup and pooled, and the agreement of phase at shared positions against a probability of one in three per position (Supplementary Table S8).

***Statistics***

Contingency tests over individual introns are not reported: orthologous introns descend from one ancestral intron, and the intron-level contrast between depth classes is inflated by some 150 orders of magnitude. The odds ratio over genome–position pairs (695 against 163 observations) removes replication by paralogue but not by common descent, and is a third view of the same contrast rather than independent support. The depth–violation regression is quasi-completely separated, so maximum likelihood is biased away from the null; the Firth estimate is quoted, with unpenalized maximum likelihood (odds ratio 0.129, P = 7.2 × 10⁻⁴) and a permutation test (P = 0.001) beside it. The cross-lineage paired test is one-sided because the direction was specified before the algal and fern lineages were added; the two-sided value is P = 0.0024. Merging the metazoans leaves 13 lineages and P = 0.0007, and merging the algal groups leaves 11 and P = 0.0015; the division used is not the one that returns the smallest value.

***Scope of the method***

Three conditions decide whether this measurement can be made on a family. The Pfam profile must resolve the repeat as two separate envelopes, a property of the profile rather than of the protein (nine of 28 candidate *A. thaliana* repeat families do). The lineages compared must be intron-rich, which excludes the prokaryotes and with them the donor lineages a protein phylogeny would try to name. And the sample must be large enough for depth to stand for age: the five positions separate from the others by an order of magnitude because 146 genomes were scored, and in a sample of ten they would not. The whole screen (160 genomes) runs in hours on one machine.

**Supplementary figures**

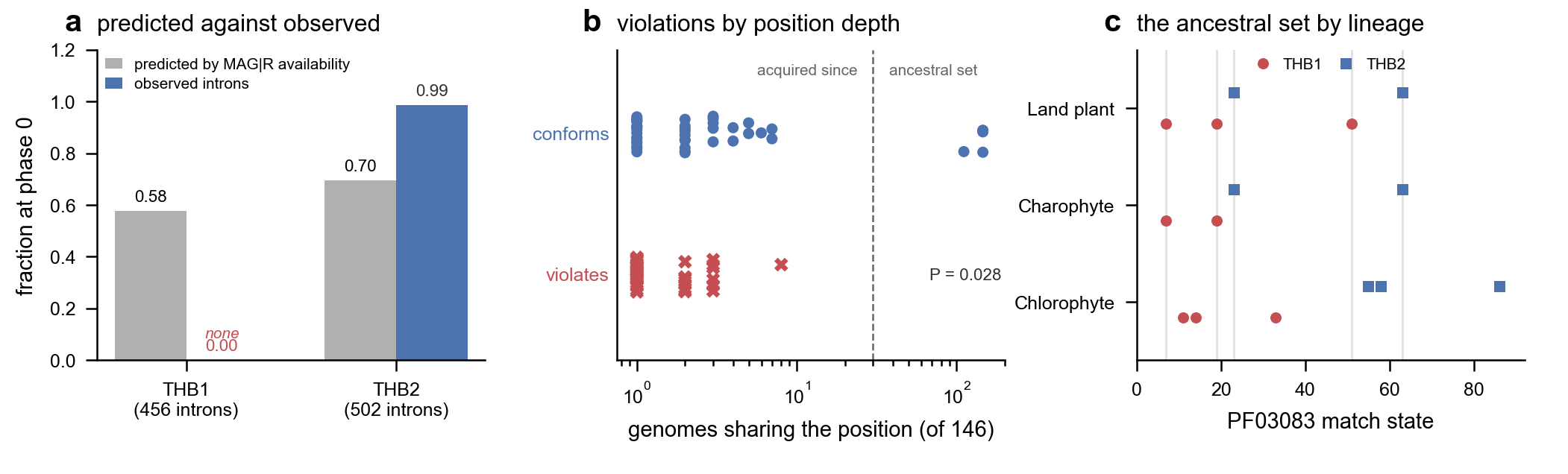

**Supplementary Fig. S1.** The register is inherited and is not written in the coding sequence. **(a)** Phase-0 fraction of each protodomain predicted by proto-splice availability over unoccupied MAG|R sites (gray) and observed (blue), in the 13 land-plant genomes with coding sequence. **(b)** Fraction of introns breaking the register at each match-state position against the number of genomes sharing the position: the five ancestral positions carry 13,343 introns of which 9 break the register, the shallower positions 173 of which 80 do. **(c)** The five ancestral positions in land plants, charophytes and chlorophytes.

**Alt text** Three panels: paired bars comparing the phase-0 fraction predicted by proto-splice sites (gray) with the observed fraction (blue) in each THB; a scatter of the fraction of introns breaking the register against the number of genomes sharing each position, with the deep positions at zero; and a presence grid of the five ancestral positions in land plants, charophytes and chlorophytes.

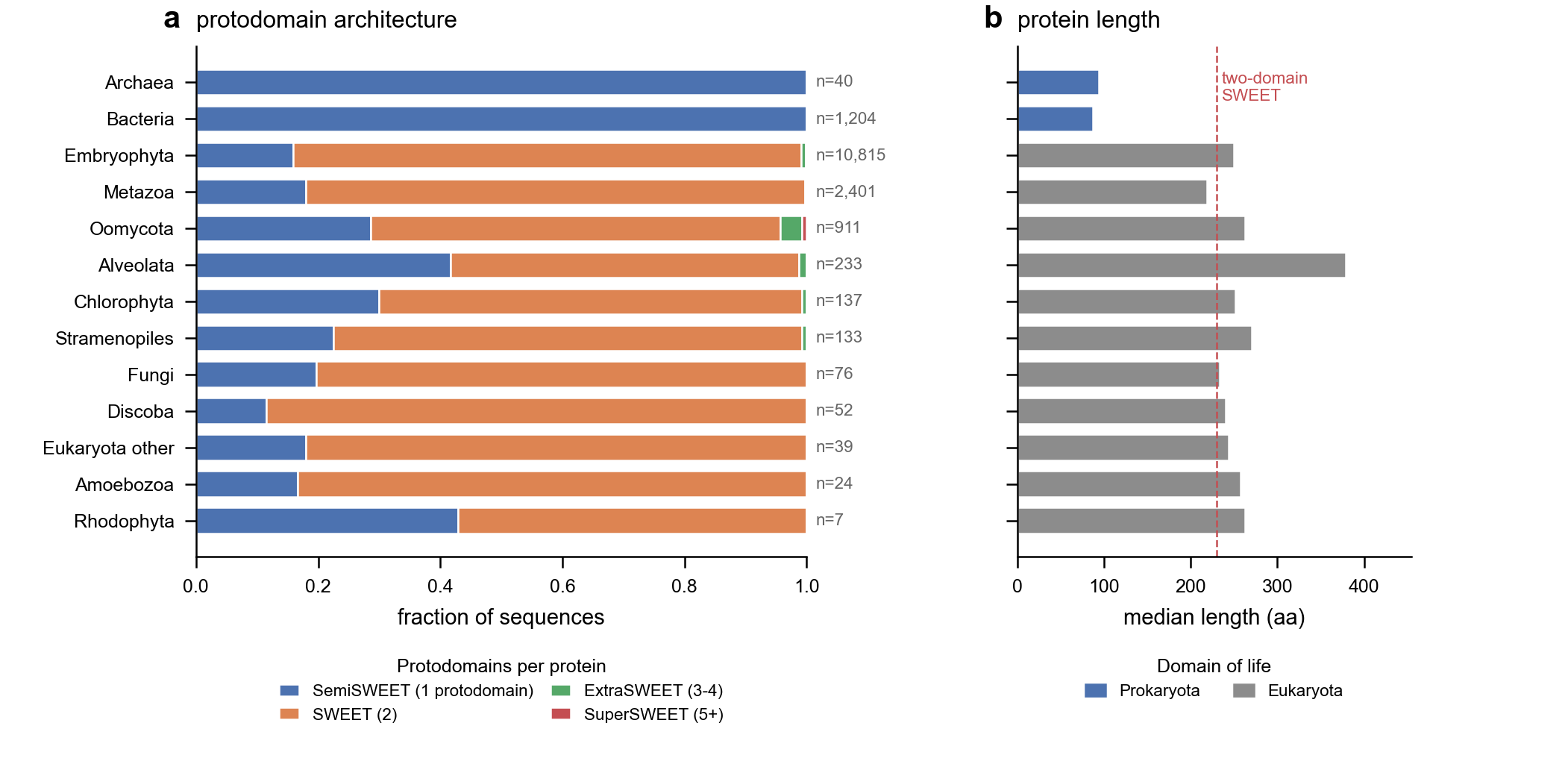

**Supplementary Fig. S2.** Single-THB SemiSWEETs are prokaryotic and two-THB SWEETs predominate in eukaryotes. **(a)** Architecture of 16,072 PF03083 proteins from 2,823 species in 13 lineage groups, by the number of PF03083 domains per protein. **(b)** Median protein length by lineage group.

**Alt text** Two panels for 16,072 PF03083 proteins: stacked bars of one-domain and two-domain proteins in 13 lineage groups, archaea and bacteria almost entirely one-domain; and median protein length per group.

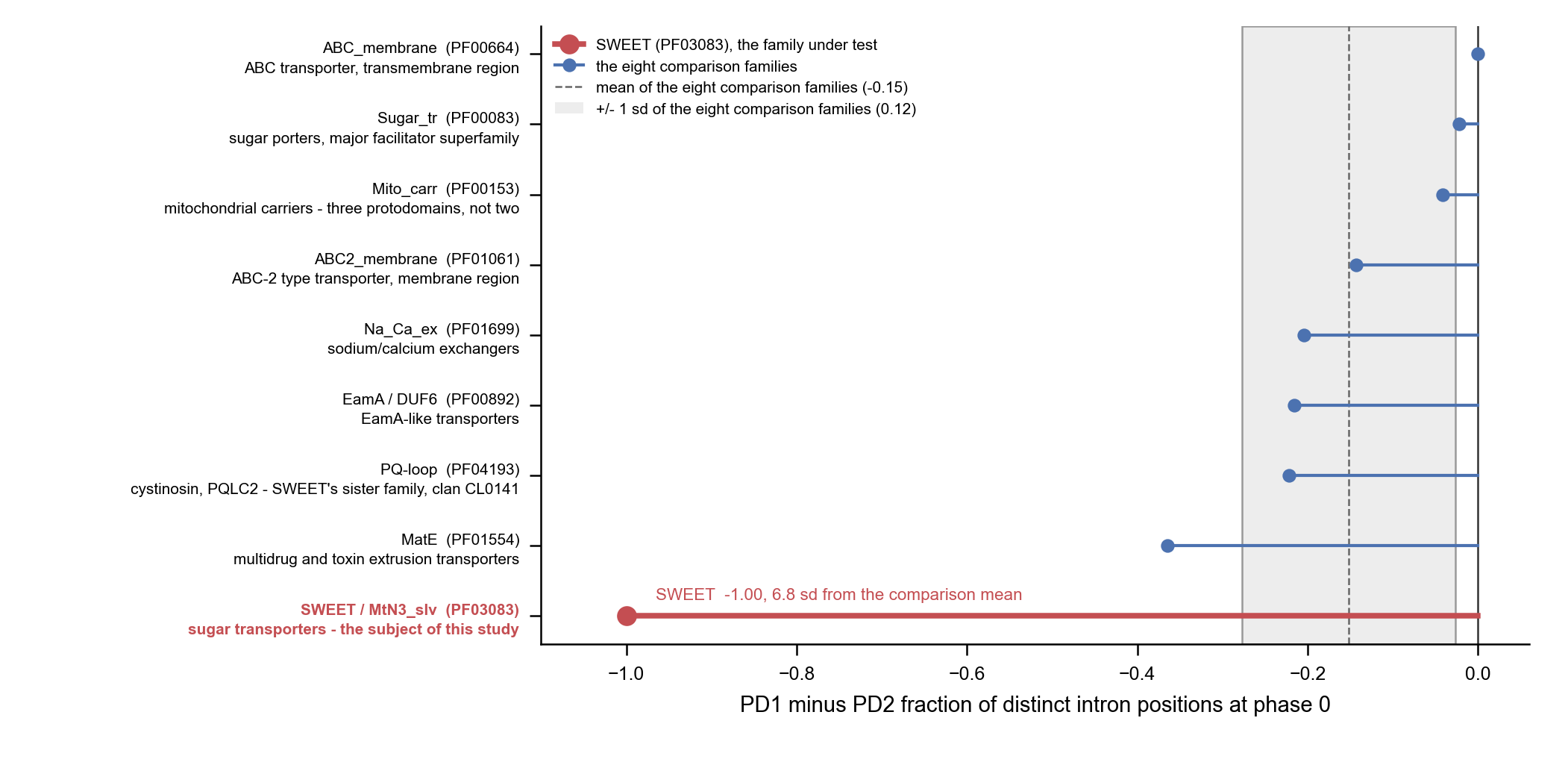

**Supplementary Fig. S3.** Among nine *A. thaliana* repeat families, only SWEET segregates intron phase between its repeats. Difference in phase-0 fraction between the first and second repeat, counted over match-state positions recurring in at least two species; dashed line and gray band, mean (−0.15) and standard deviation (0.12) of the eight comparison families. SWEET (red) lies at −1.00.

**Alt text** A dot plot of nine Arabidopsis repeat families on an axis of the difference in phase-0 fraction between the two repeats; eight families cluster near zero inside a gray band, and SWEET, in red, lies at minus one.

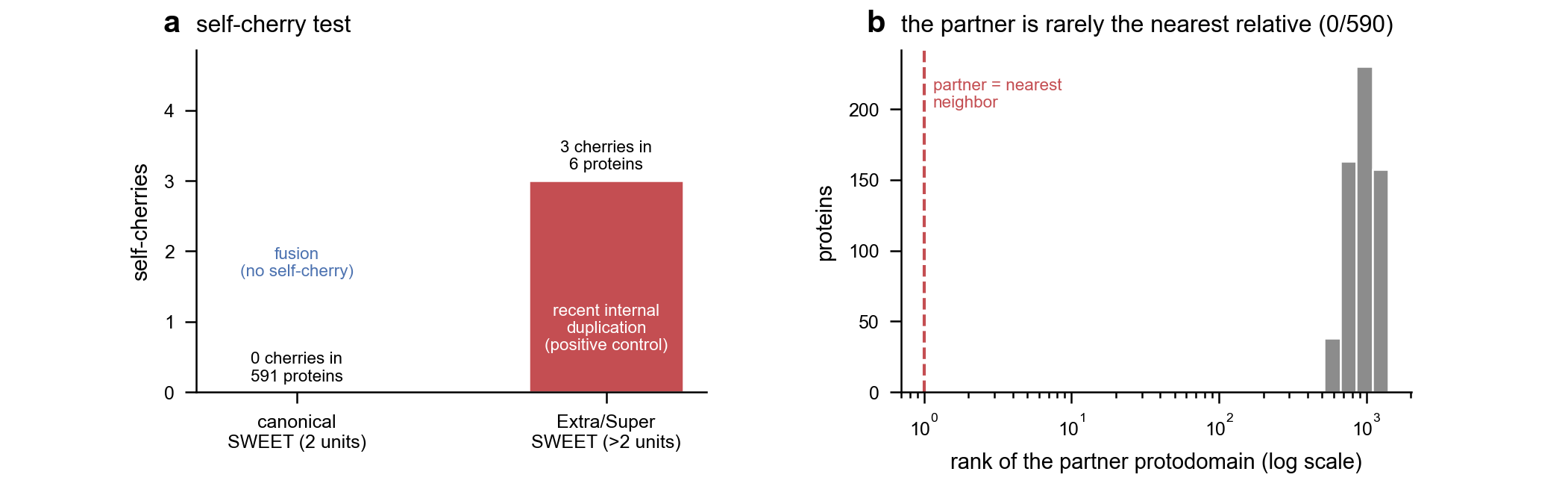

**Supplementary Fig. S4.** The two protodomains of one SWEET are not each other's closest relatives. **(a)** Self-cherries in a maximum-likelihood tree of 1,412 protodomains: none among 591 two-domain proteins, three among six proteins with three or more protodomains (positive control). **(b)** The sister question asked without a tree: the rank of each protein's partner protodomain by maximum-likelihood distance (median 941).

**Alt text** Two panels testing whether the two protodomains of one protein are each other's closest relatives: none of the canonical two-domain proteins pairs its own protodomains, whereas multi-domain proteins do; and the rank of each protein's partner protodomain by distance, far from the nearest.

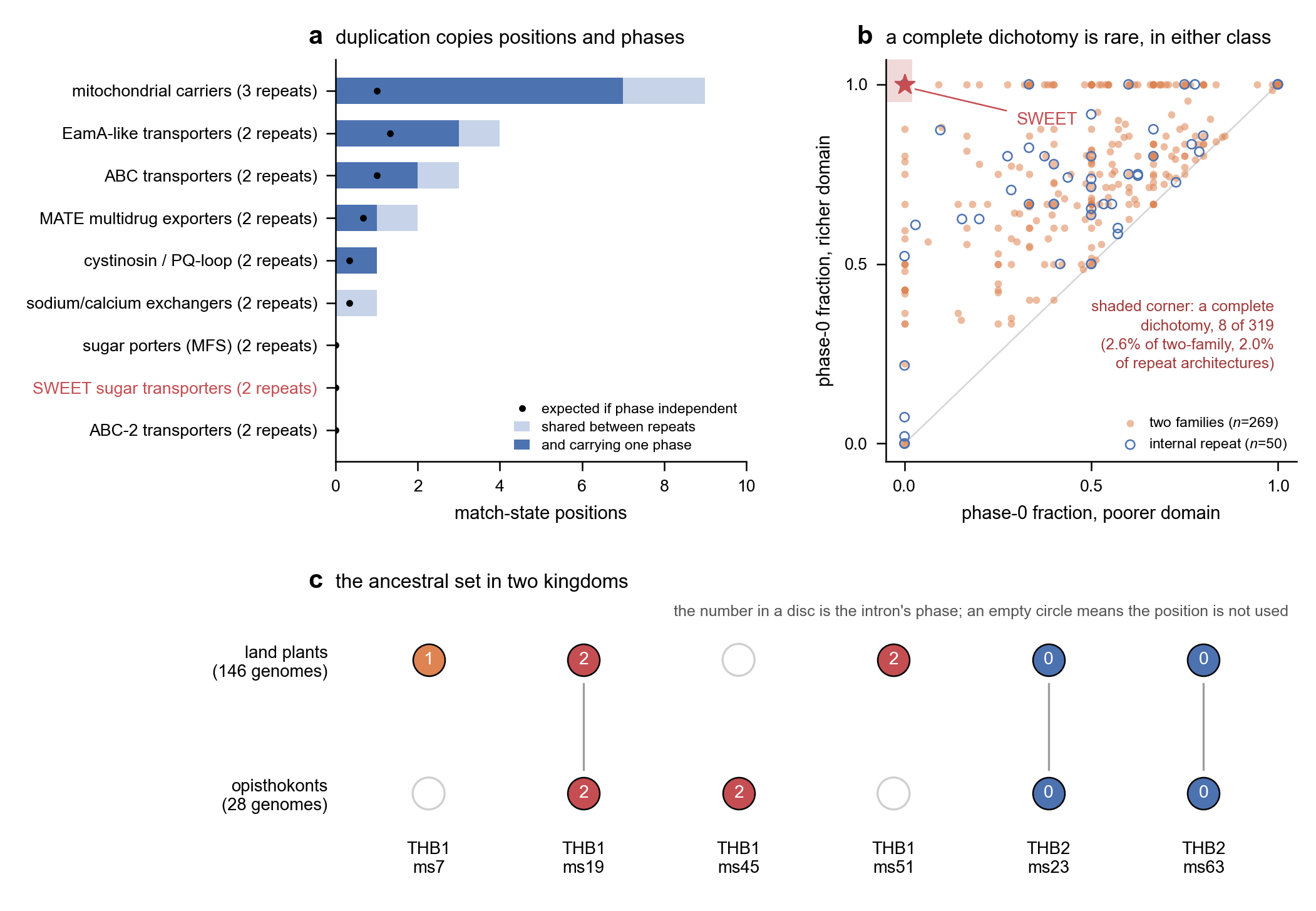

**Supplementary Fig. S5.** Calibrated on proteins of known origin, the measurement detects duplication and shows that complete phase segregation is rare. **(a)** Match-state positions shared between repeats (pale bars) and the shared positions carrying one phase in every repeat (solid bars) in nine repeat families, with the agreement expected by chance (dot): mitochondrial carriers (Mito_carr, PF00153), EamA-like transporters (PF00892), ABC transporters (ABC_membrane, PF00664), MATE exporters (PF01554), the PQ-loop family (PF04193), sodium/calcium exchangers (Na_Ca_ex, PF01699), sugar porters (Sugar_tr, PF00083), SWEET (MtN3_slv, PF03083; red) and ABC-2 transporters (ABC2_membrane, PF01061). **(b)** Phase-0 fraction of the first against the second domain for the 319 two-domain architectures of the *A. thaliana* proteome with at least five introns per domain; open circles, internal repeats; filled circles, two different families; star, SWEET; shaded corner, complete segregation. **(c)** The five land-plant ancestral positions and the deep opisthokont positions, with the phase each carries in each group.

**Alt text** Three panels: bars of positions shared between repeats, and of those carrying one phase, in nine repeat families, with SWEET at zero; a scatter of the phase-0 fraction of one domain against the other for two-domain architectures, SWEET as a star in the corner of complete segregation; and a grid of the land-plant and opisthokont deep positions with the phase each carries.

**Supplementary tables**

Fifteen tables, numbered by order of first citation in the main text. Each answers one question; where a question needs more than one kind of row, the blocks are named below.

| **Table** | **Content** |
| --- | --- |
| S1 | Gene models, PF03083 envelopes and the intron map of the 17 Arabidopsis thaliana SWEET genes: one row per gene (block A) and one row per intron (block B). |
| S2 | Intron phases and coordinates checked against Ensembl Plants TAIR10 and IRGSP-1.0 across all isoforms (A), NCBI RefSeq (B), PlantIntronDB (C) and the TAIR10 representative models (D), and recomputed independently (E). |
| S3 | Sequence variation at the junction introns of the A. thaliana SWEET genes in the 1001 Genomes panel (A), recomputed from Ensembl Plants variation (B). |
| S4 | Every genome considered: screening record with source, accession, annotation release, outcome and phase counts (A); per-genome register (B); character states of the 43 taxa of figure 6 (C); the 14 lineages of table 3 (D). |
| S5 | Protodomain intron map of every genome analyzed (A), and the introns of A placed on a PF03083 match state (B). |
| S6 | Distinct SWEET intron positions in match-state coordinates: every position with its depth, introns, modal phase and departures (A); positions by lineage (B); the same introns in envelope-offset coordinates (C). |
| S7 | The genome-wide phase distribution (A), the background null model (B), the depth-violation regression under three estimators (C), the dichotomous depth test at every placement of the cut (D), the depth contrast with likely annotation errors removed (E) and the splice sites of the introns tested (F). |
| S8 | The ancestral positions looked for outside the green plants: opisthokont introns placed on match states (A), the positions they resolve into (B), proto-splice motifs at each animal intron (C), motif availability per profile column (D), the deep set with each opisthokont lineage dropped in turn (E); the eukaryote-wide survey: genomes attempted (F), introns placed on match states (G), positions by supergroup (H), the six positions across the lineages of figure 5 (I), introns near each shared position (J) and the overlap tests (K); the model of intron gain and loss: presence by lineage (L), fits (M), TimeTree node ages (N), posteriors at the deep nodes (O) and the simulation check (P); and the protist introns at the shared positions placed by alignment (Q) and tested against RNA-seq reads (R), with every run searched (S). |
| S9 | Census of PF03083 proteins in UniProtKB by lineage group (A) and per protein, with the clan CL0141 assignment (B); the census's bacterial and archaeal proteins by phylum and number of THBs (C); the complete Asgard archaeal genomes and two positive controls scanned with the PF03083 and PQ-loop profiles (D), and every protein of those genomes with a domain of either family (E). |
| S10 | Congruence of the THB1 and THB2 identity matrices over 3,081 pairs of 79 curated land-plant genes (A) and the length-matched controls (B). |
| S11 | Nei–Gojobori substitution rates for 31 A. thaliana paralogue pairs, whole alignment (A) and by protodomain (B). |
| S12 | Proto-splice site availability by phase and protodomain in 13 land-plant genomes, under four motif definitions. |
| S13 | The eight A. thaliana control repeat families: phase composition (A), match-state positions (B) and intron map (C). |
| S14 | Calibration on proteins of known origin: shared positions and phase agreement in nine repeat families (A), every two-domain architecture of the A. thaliana proteome (B) and its introns (C). |
| S15 | Composition and resolution of the protodomain tree, the sampling of the donor lineages, and the tree-free sister test. |
